# An Evolutionarily Conserved Cardiomyocyte State Enables Heart Regeneration

**DOI:** 10.64898/2026.12.10.772045

**Authors:** Kathryn Berg, Eddie T Padilla, Dylan Le, Hyunji An, Kyla Hughes, Michael A Trembley, Hui-Min Yin, Afnan Alzamrooni, Parisa Shabani, Rachel Lopez-Schenk, Jiehui Chen, Stephen P Sanders, Chrystalle Katte Carreon, Christoph Sandmann, Christine E Seidman, Jonathan G Seidman, Ahmed Abdel-latif, Caroline E Burns, C Geoffrey Burns, William T Pu, Miao Cui

**Affiliations:** Department of Cardiology, Boston Children’s Hospital; Boston, MA, USA; Department of Genetics, Harvard Medical School; Boston, MA, USA; Harvard Stem Cell Institute; Cambridge, MA, USA; Division of Cardiology, Department of Internal Medicine, Frankel Cardiovascular Center, University of Michigan; Ann Arbor, MI, USA; Ann Arbor VA Healthcare System, Ann Arbor, MI, USA; Department of Pediatrics, Harvard Medical School; Boston, MA, USA; The Stella and Richard Van Praagh Cardiac Registry, Boston Children’s Hospital; Boston, MA, USA; Division of Cardiovascular Medicine, Brigham and Women’s Hospital; Boston, MA, USA; Department of Pathology, Harvard Medical School; Boston, MA, USA; Department of Pathology, Boston Children’s Hospital; Boston, MA, USA; Division of Medical Sciences, Harvard Medical School; Boston, MA, USA

## Abstract

Regeneration of tissues lacking dedicated stem cells requires differentiated cells to regain regenerative competence, yet the cellular and molecular basis for this remains poorly understood. Here, we identify an evolutionarily conserved regeneration-competent cardiomyocyte state (RegenCM) associated with vertebrate cardiac regenerative capacity and transiently present in human infants. Genetic tracing and selective ablation show RegenCMs preferentially contribute to and are required for neonatal heart regeneration. RegenCMs integrate distinct molecular programs supporting proliferation, stress adaptation, and structural remodeling, with individual components mediating complementary regenerative functions. Using transcriptional regulatory programs conserved in mouse and human RegenCMs, we identified transcription factor combinations that restore the RegenCM program in human cardiomyocytes and improve cardiac repair in mice beyond the neonatal regenerative window. These findings establish regenerative competence as a conserved and experimentally manipulable state of differentiated cells.

## Main Text

Harnessing tissues’ innate capacity for repair is a longstanding goal of regenerative medicine. Across the animal kingdom, regenerative capacity ranges from near whole-body regeneration in planarians and hydra to distinct organ regeneration in zebrafish and salamanders (*1*). In mammals, sustainable regeneration is far more restricted and often occurs in tissues that house dedicated stem or progenitor cell populations, such as the intestinal epithelium, hematopoietic system, and skeletal muscle (*2*). Mammalian organs that have limited or no stem cell activity in adult stages, such as the heart, therefore have little capacity to replace cells lost to injury. Understanding how regeneration can occur in organs that lack a stem cell niche could therefore reveal alternative principles and potential therapeutics for tissue repair.

Unlike in adults, the neonatal heart provides an example of such stem cell-independent regeneration. Cardiac injury during the early post-birth period can be accompanied by substantial myocardial regeneration in several mammalian species, including mice, pigs, and potentially humans (*3–5*). In mice, this cardiac regenerative capacity declines within the first week after birth from being regenerative at postnatal day 1 (P1) to non-regenerative by P7 (*6*). Neonatal heart regeneration is mediated by pre-existing cardiomyocytes (CMs), which can dedifferentiate, proliferate, and subsequently rebuild functional myocardium following injury (*7*). The ability of differentiated CMs to mount an effective regenerative response raises a fundamental question: what makes a differentiated cell competent to regenerate, and why is this competence lost with maturation?

Although CM proliferation is a hallmark of heart regeneration, proliferation alone may not define regenerative competence. Regenerating CMs must also survive injury-induced stress while coordinating the metabolic, proteostatic, and structural demands of cell-cycle re-entry and subsequent functional recovery (*8*). Moreover, not all pre-existing CMs contribute equally to regeneration, raising the possibility that regenerative potential is not distributed uniformly but instead resides in a specialized cellular state (*9, 10*). Whether such a regeneration-competent CM state exists, is conserved across regenerative species, or can be experimentally reconstructed in regeneration-deficient CMs remains unknown.

Here, by leveraging natural variation in cardiac regenerative capacity across species and developmental stages, we establish an evolutionarily conserved regeneration-competent cardiomyocyte state (deemed ‘RegenCM’), present phylogenetically in zebrafish, rodents and human infants. RegenCMs preferentially contribute to regenerated myocardium and are specifically required for neonatal heart regeneration. We further show that regenerative competence is distinct from proliferation or developmental immaturity and integrates molecular programs supporting cell-cycle activity, stress adaptation, metabolism, and cytoskeletal remodeling. Importantly, this counteracts the paradigm that regenerative capacity limited to the neonatal period is simply continued growth, versus a distinct, injury-induced process (*11*). Finally, re-activation of the RegenCM state in regeneration-deficient CMs restores regenerative properties and improves cardiac repair. Together, our findings identify regenerative competence as a conserved and manipulable state of differentiated cardiomyocytes and establish a framework for understanding, and potentially reactivating, stem-cell-independent tissue regeneration.

## Results

### A specialized cardiomyocyte state is evolutionarily conserved in regenerative vertebrates

Cardiac regenerative capacity varies markedly across species and developmental stages (**Fig. 1A**). Adult zebrafish regenerate injured myocardium throughout life, whereas mammalian cardiac regeneration is generally restricted to early postnatal development (*5, 12*). This regenerative capacity can also differ widely between related species: adult spiny mice (*Acomys dimidiatus*) can elicit greater cardiac repair than adult house mice (*Mus*) (*13, 14*), while adult zebrafish (*Danio rerio*) mount a more complete regenerative response than adult medaka fish (*Oryzias latipes*) (*15, 16*). To determine whether cardiomyocyte (CM)-intrinsic mechanisms are associated with these differences in regenerative capability, we integrated published single-nucleus RNAseq (snRNAseq) datasets of regenerative adult *Danio* (*17*), *Acomys* (*13*), and neonatal *Mus* Postnatal Day 1 (P1) CM (*18*) together with non-regenerative adult *Mus* CM (*19*). Cardiomyocytes from the adult regenerative species clustered more closely with the younger, neonatal *Mus* CM than the adult *Mus* CM, suggesting a shared transcriptional CM state associated with cardiac regenerative capacity (**Fig. S1A, B**).

**Fig. 1.**
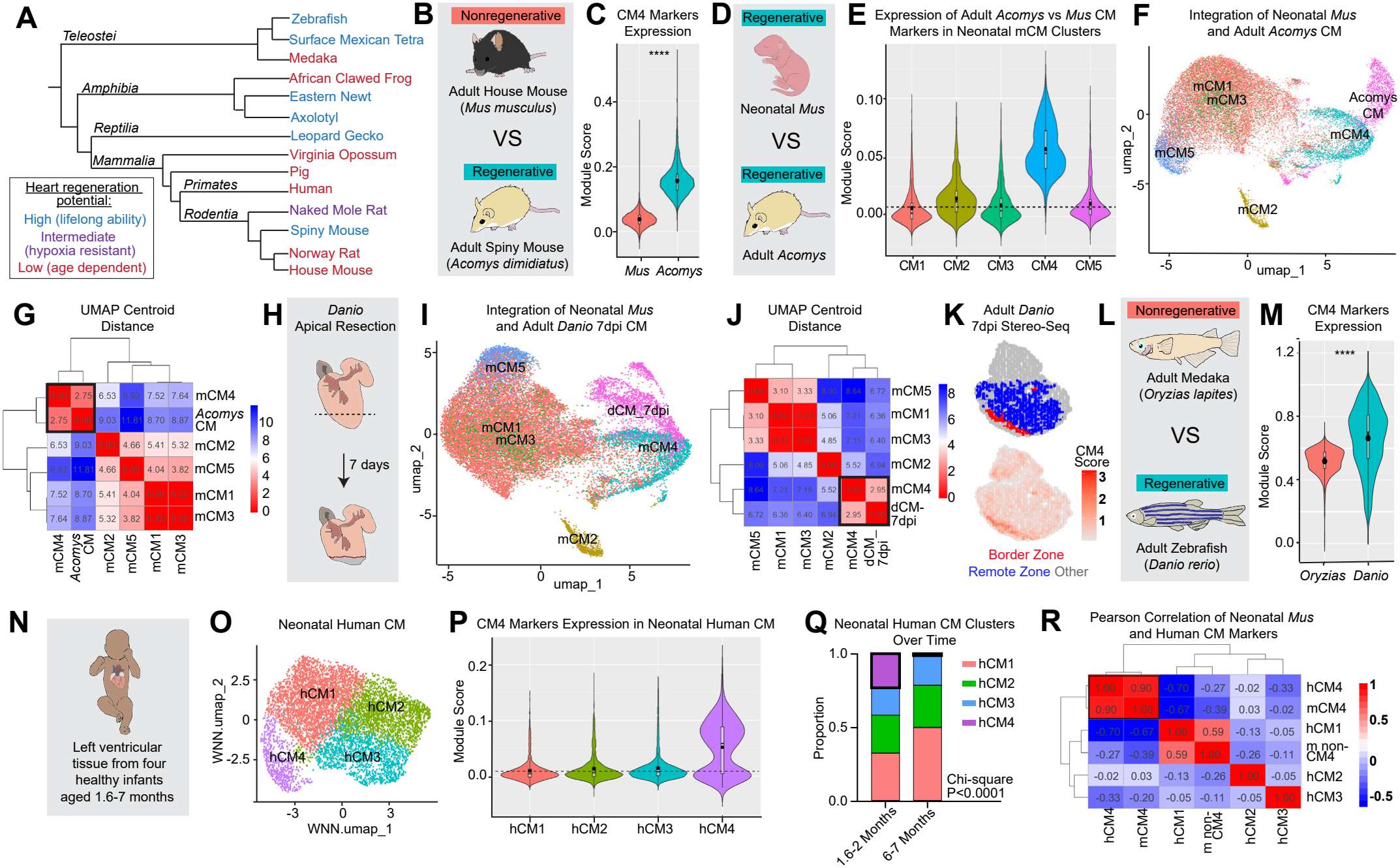
Identification of an evolutionarily conserved regenerative state of cardiomyocytes. **(A)** Phylogenetic tree of model species with varying degrees of cardiac regenerative capacity. **(B)** Species comparison within adult *Muridae*. **(C)** Violin plot showing expression module score of CM4 markers in adult *Mus* (*19*) and adult *Acomys* CM (# nuclei: *Mus*:-8840, *Acomys*-2068). **(D)** Species comparison of adult *Acomys* and neonatal *Mus* (*18*). **(E)** Violin plot for module scores of adult *Acomys* versus *Mus* markers in a snRNAseq dataset of neonatal *Mus* CM (# nuclei: CM1-14531, CM2-991, CM3-2066, CM4-2393, CM5-1756). Black dotted line denotes the baseline expression of CM1 for comparison. **(F)** UMAP Plot of integrated adult *Acomys* CM (aCM) with neonatal mCM (mCM). **(G)** Pairwise Euclidean distances between UMAP clusters from (F), highlighting high transcriptome similarity between neonatal mCM4 and *Acomys* adult CM (boxed). **(H)** Heart injury model for an adult zebrafish through apical resection. **(I)** UMAP Plot of integrated adult *Danio* CM at 7dpi (dCM_7dpi) with neonatal mCM (# nuclei: *Danio_7dpi*-2131). **(J)** Pairwise Euclidean distances between UMAP clusters from (I), with boxed groups highlighting the transcriptome similarity between neonatal mCM4 and adult *Danio_7dpi* CM. **(K)** Spatial module score showing expression of CM4 markers in regenerating *Danio* hearts at 7dpi. Spatial transcriptomics was analyzed using Stereo-seq (n: 7dpi-12) (*22*). **(L)** Species comparison within *Teleostei*. **(M)** Violin plot showing expression module score of CM4 markers in Adult *Oryzias* and Adult *Danio* CM in an integrated snRNAseq object (*16*) (# nuclei: *Oryzias*-1975, *Danio*-3210). **(N)** Human infant samples for multiomic analysis (*25*). **(O)** UMAP of human neonatal CM (hCM) with *de novo* clustering (# nuclei: hCM1-3129, hCM2-2070, hCM3-1513, hCM4-576). **(P)** Violin plot of CM4 markers module score in human neonatal CM clusters. Black dotted line denotes the baseline expression from hCM1 for comparison. **(Q)** Proportion of each hCM group over time**. (R)** Correlation matrix of module scores for markers of each mCM and hCM cluster performed in the hCM snRNAseq object. **Statistics:** \*\*\*\**P* ≤ 0.0001. Statistics used were Wilcoxon rank sum tests with continuity correction (C, M) and Chi-square test (Q). **Abbreviations:** CM-Cardiomyocytes, dpi-Days Post Injury, hCM-Human cardiomyocytes, mCM-Mouse cardiomyocytes.

We have previously identified a unique cardiomyocyte subpopulation in the neonatal *Mus* heart, called CM4, that is enriched at P1 but markedly declines as cardiac regenerative capacity is lost by P8 (*18, 20*). We therefore asked whether the CM4 state contributes to the transcriptional similarity among regenerative cardiomyocytes across *Muridae* species. Cluster analysis revealed a decreasing percentage of CM4 *Mus* nuclei over time, decreasing from ∼24% at P1 to under 2% in adult, while the regenerative *Acomys* adult had ∼12%, higher than even the P8 *Mus* (**Fig. S1C**). Further, *Mus* CM4 marker genes were collectively expressed at significantly higher levels in adult *Acomys* than in adult *Mus* CM (**Fig. 1B, C**). Conversely, genes significantly enriched in adult *Acomys* CM compared to adult *Mus* were preferentially expressed in the CM4 population compared with other neonatal *Mus* CM clusters (**Fig. 1D, E; Supp Data S1**). Integration of adult *Acomys* and neonatal *Mus* CM populations revealed that *Acomys* clustered most closely with *Mus* CM4 at a whole transcriptome level than with any other *Mus* CM group (**Fig. 1F, G**), indicating that not only do adult *Acomys* CM express a higher CM4 program than adult *Mus* CM, but the CM4 program drives the predominant difference between their CM cell states.

Next, we wanted to assess if the CM4 program contributes to active cardiac repair in zebrafish, given the zebrafish is one of the most established models of cardiac regeneration, capable of complete functional regeneration within 2 months of injury (*21*). To address this, we adopted an apical resection model whereby ∼20% of the ventricular apex is excised and the animal is allowed to recover (**Fig. 1H**) (*12*). Integration based on orthologous genes showed that CM from regenerative adult *Danio* collected 7 days post apical resection injury (dpi) were most transcriptionally similar to CM4 among neonatal *Mus* CM populations (**Fig. 1I, J**). Further, using a SpaTial Enhanced REsolution Omics (Stereo-seq) dataset of adult 7dpi *Danio* hearts (*22*), we found that the CM4 program is strongly and specifically expressed in the cardiac blastema at the wound edge (**Fig. 1K**), a region of de-differentiated, proliferative CM akin to the mammalian border zone (*23*). In line with this, we had previously found that the CM4 state was upregulated near the injury border in regenerating neonatal mouse hearts (*20*). To determine whether the *Mus* CM4 program is therefore associated with the different regeneration competence seen in teleost species, we compared published single-cell (sc) RNA-seq data from uninjured CMs of the regenerative adult *Danio* and the nonregenerative adult medaka (*Oryzias latipes*) (*16*) (**Fig. 1L; Supp Data S2**). The CM4 program was significantly enriched in adult *Danio* CMs (**Fig. 1M**), implying that at least part of their specialized CM signature is due to the CM4 state, even at baseline. Additionally, integration of adult *Mus*, *Acomys*, and *Danio* CM datasets revealed a progressive increase in the CM4 program that paralleled their regenerative capacities (**Fig. S1D**). Together, these findings indicate that the CM4 transcriptional program is not unique to the neonatal mouse heart but defines a conserved cardiomyocyte state associated with regenerative capacity across evolutionarily distant vertebrate species.

### A CM4-like state is present in human infants

Clinical observations suggest that the human heart may retain substantial reparative capacity shortly after birth, including reports of functional recovery following severe neonatal ischemic injury (*3, 24*). We therefore asked whether the CM4 population is also present in the human infant heart and whether, like in mice, its abundance changes with age. Four samples of left ventricular myocardium from infants without known cardiac disease spanning 1.5-7 months of age (3 of which have been previously published (*25*)) were processed for single-cell multiome analysis including both RNA and Assay for Transposase-Accessible Chromatin (ATAC) sequencing data (**Fig. 1N**). Weighted Nearest Neighbor (WNN) analysis integrating snRNA and snATAC sequencing data identified four cardiomyocyte populations, designated hCM1–hCM4 (**Fig. 1O**). Among these populations, hCM4 showed the strongest expression of the CM4 gene program and the greatest transcriptional similarity to neonatal *Mus* CM4 compared to other hCM groups (**Fig. 1P; Fig. S1E-F**). Comparable to mice, the proportion of hCM4 declined markedly with age, from approximately 20% at 1.5–2 months to less than 3% at 6–7 months (**Fig. 1Q**). This decline was accompanied by an increase in hCM1, whose transcriptional profile was most strongly associated with the *Mus* non-CM4 state (**Fig. 1R; Fig. S1G; Supp Data S3**). This pattern parallels our previous observation in mice that CM4 transitions toward the more mature CM1 state during the first postnatal week (*18*), suggesting a conserved postnatal shift away from the CM4 state. Furthermore, genes distinguishing hCM4 from other human cardiomyocyte populations were enriched for many of the same Gene Ontology (GO) pathways previously identified in mouse CM4, including oxidative phosphorylation, glycolysis, MYC and mTORC1 signaling pathways (**Fig. S1H; Supp Data S4**).

Together, these cross-species analyses identify the CM4 program as a conserved cardiomyocyte state associated with cardiac regenerative capacity. CM4-like cardiomyocytes are enriched in regeneration-competent species such as the adult *Acomys* and zebrafish, and the conserved CM4 program is activated at the site of injury during zebrafish and mouse cardiac repair. Furthermore, CM4-like CM are present transiently in the human heart during early infancy, possibly providing an explanation for the reported cardiac repair in neonatal patients.

### Acta2 genetically marks CM4-enriched cardiomyocytes in mice

Having identified CM4 as a conserved cardiomyocyte state associated with regenerative capacity, we next sought to genetically label these cells *in vivo* and determine their functional contribution to heart regeneration. We therefore used genetically tractable neonatal mouse models for these studies. Like many genes associated with cardiomyocyte immaturity, *Smooth muscle α-2 actin* (*Acta2)* is significantly higher in CM4 vs other neonatal CM clusters, making it an appealing marker for the CM4 state (**Fig. 2A**) (*18, 20, 26*). *Acta2* is most highly expressed in CM4 at 1-day post-MI, though it is significantly enriched in CM4 regardless of injury (**Fig. S2A**). To genetically label *Acta2*-expressing cells, we crossed tamoxifen-inducible *Acta2^CreERT2^* mice with the nuclear TdTomato reporter *Ai75* (*LSL-NLS-TdTomato*) (*27, 28*) (**Fig. 2B**). Tamoxifen administration permanently labeled *Acta2*+ cells with nuclear TdTomato (TdTom), enabling their temporal tracing and nuclear isolation.

**Fig. 2.**
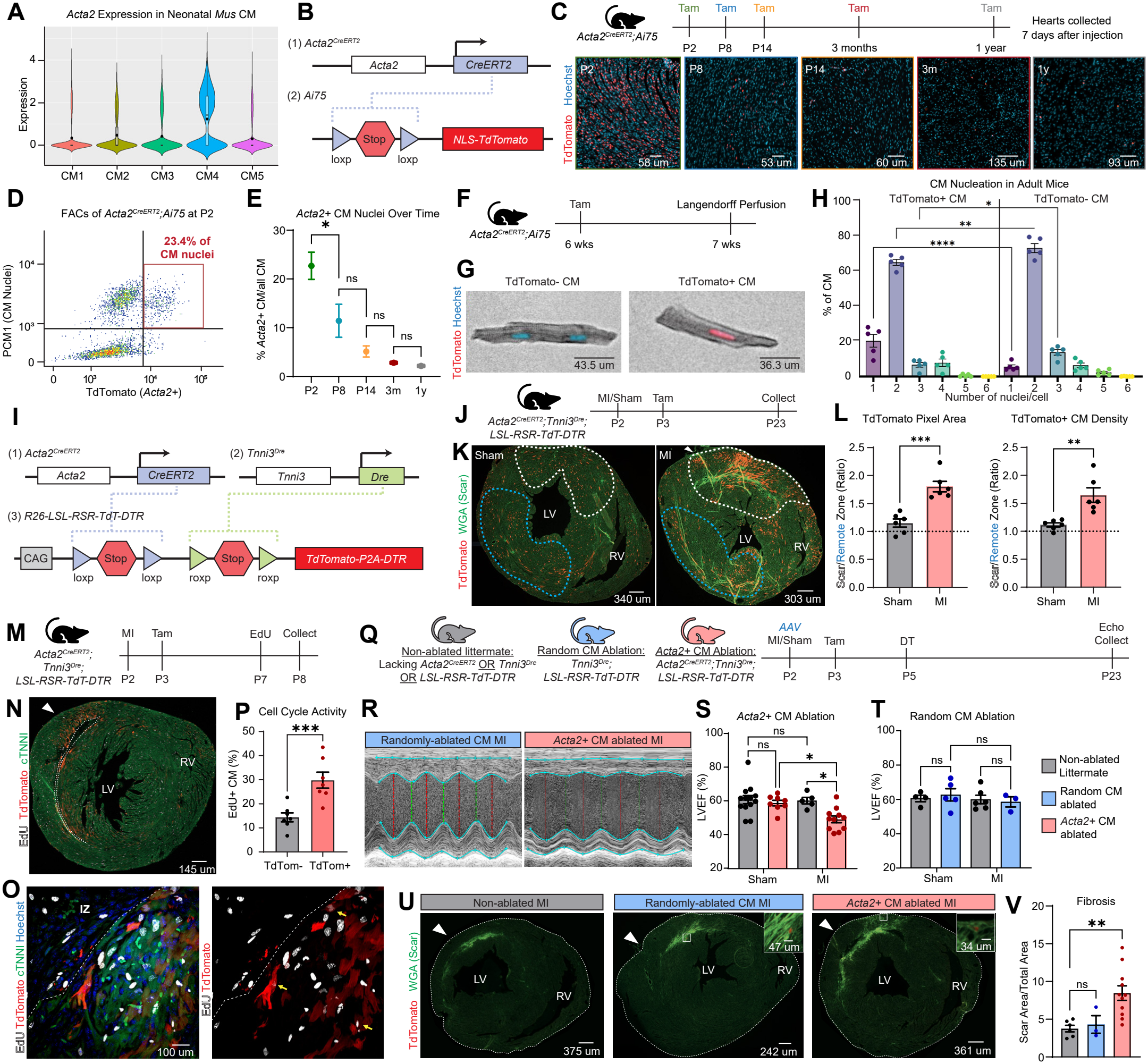
*Acta2* positive cardiomyocytes contribute to heart regeneration in mice. **(A)** Adapted violin plot of *Acta2* expression in a snRNAseq dataset of neonatal *Mus* CM clusters from (*20*). **(B)** Alleles of the *Acta2^CreERT2^;Ai75* mouse line (*27, 28*). **(C)** (top) Schema to label *Acta2*+ nuclei over time using the *Acta2^CreERT2^;Ai75* mouse line. (bottom) Immunofluorescent images of TdTomato positive nuclei (red) over time. Nuclei are given in blue. **(D)** Example of FACs using the *Acta2^CreERT2^;Ai75* mouse line injected with tamoxifen at P2 (# nuclei: 8667). CM nuclei are labeled with PCM1. **(E)** Proportion of *Acta2*+ CM nuclei over time using the *Acta2^CreERT2^;Ai75* mouse line (n=3 for all ages). See labeling schema in (C). **(F)** Schema to label/isolate *Acta2*+ CM in adult *Acta2^CreERT2^;Ai75* mice. **(G)** Example of isolated binuclear TdTom- and mononuclear TdTom+ CM. **(H)** Percentages of CM with varying nucleation in TdTom- and TdTom+ CM (n=5, > 200 cells per heart). **(I)** Alleles of the *Acta2^CreERT2^;Tnni3^Dre^;LSL-RSR-TdT-DTR* mouse line (*27, 30, 83*). **(J)** Schema to label *Acta2*+ CM following MI/Sham surgery in the *Acta2^CreERT2^;Tnni3^Dre^;LSL-RSR-TdT-DTR* mouse line. **(K)** Immunofluorescent image of TdTom+ CM (red) and the scar (WGA, green) in hearts 3 weeks post P2 MI/Sham surgery. A white dotted line indicates injured area, a blue dotted line indicates the remote zone, and a white arrowhead indicates the suture position. **(L)** TdTom pixel area and TdTom+ CM density in the scar area versus the remote zone in either Sham or MI hearts from (K) (n: Sham=6, MI=6). **(M)** Schema to label proliferation of *Acta2*+ CM in the *Acta2^CreERT2^;Tnni3^Dre^;LSL-RSR-TdT-DTR* mouse line following MI surgery. **(N)** Immunofluorescent image of CM (cTNNI) positive for TdTom (red) and EdU (white) in the borderzone 5 days post P2 MI surgery. A white dotted line indicates the infarct zone, and a white arrowhead indicates the suture position. **(O)** Close up of (N) serial section showing CM (cTNNI, green) double positive for TdTom (red) and EdU (white) with yellow arrows. A white dotted line indicates the infarct zone. **(P)** Proportion of EdU positive nuclei in TdTom- and TdTom+ CM (n=7). **(Q)** Schema to ablate *Acta2*+ CM, random CM, or no CM after MI/Sham surgery using DT in the *Acta2^CreERT2^;Tnni3^Dre^;LSL-RSR-TdT-DTR* mouse line. **(R)** Representative echocardiography m-mode traces for random-CM ablated and *Acta2+* CM ablated hearts at 3 weeks post P2 MI surgery. **(S)** Left ventricular ejection fraction of *Acta2+* CM ablated or nonablated littermates at 3 weeks post P2 MI/Sham surgery (n: nonablated Sham=13, *Acta2+* CM Sham=8, nonablated MI=5, *Acta2+* CM MI=11). **(T)** Left ventricular ejection fraction of random-CM ablated or nonablated littermates at 3 weeks post P2 MI/Sham surgery (n: nonablated Sham=4, random-CM Sham=5, nonablated MI=6, random-CM MI=3). **(U)** Immunofluorescent image of the scar (WGA, green) in hearts 3 weeks post P2 MI/Sham surgery with or without *Acta2+*/random CM ablation. A white arrowhead indicates the suture position, and insets show lingering TdTom+ CM (red). Heart section is outlined with white dotted line. **(V)** Scar area normalized to the total area in samples from (U) (n: nonablated=5, random-CM=3, *Acta2+* CM=11). **Statistics:** ns > 0.05, \**P* < 0.05, \*\**P* ≤ 0.01, \*\*\**P* ≤ 0.001, \*\*\*\**P* ≤ 0.0001. Statistics used were one-way ANOVA (E, S, T, V), one-way ANOVA with Šídák’s correction (H), unpaired, two-tailed t-test with Welch’s correction (L), and paired, two-tailed t-test (P). **Abbreviations:** CM-Cardiomyocytes, DT-Diphtheria Toxin, DTR-Diphtheria Toxin Receptor, FACs-Fluorescence-Activated Cell Sorting, LV-Left Ventricle, LVEF-Left Ventricular Ejection Fraction, MI-Myocardial Infarction, NLS-Nuclear Localization Signal, P-Postnatal Day, RV-Right Ventricle, Tam-Tamoxifen, TdTom-TdTomato, Wks-Weeks.

We first examined how the abundance of *Acta2*+ CMs changes with age. Following labeling at P2, P8, P14, 3 months, or 1-year, histological analysis revealed a pronounced decline in TdTom+ cells within the myocardium between P2 and P8 (**Fig. 2C**). Because *Acta2* is also expressed by non-CM populations, we used the CM nuclear marker PCM1 to specifically quantify TdTom+ CM nuclei by flow cytometry (**Fig. 2D**). TdTom+ CMs declined from approximately 24% at P2 to 11% at P8, followed by further gradual declines until only ∼2% remained at 3 months and 1 year (**Fig. 2E; Fig. S2B**). The small population of TdTom+ CMs persisting into adulthood exhibited a higher frequency of mononucleation and lower frequencies of bi- and trinucleation than TdTom- CMs (**Fig. 2F–H**), indicating a potentially less mature CM state (*9, 29*).

Given how *Acta2*+ CMs mirrored many spatiotemporal aspects of CM4 cells, we next determined whether neonatal *Acta2*+ CMs transcriptionally correspond to the CM4 state. We isolated TdTom+ and TdTom− CM nuclei from *Acta2^CreERT2^;Ai75* hearts at P4 following labeling at P2 and performed snRNA-seq (**Fig. S2C**). Among 5,495 CM nuclei analyzed, TdTom+ CMs contained a greater proportion of cells predicted to be in G2/M and were enriched for cell cycle-associated genes (**Fig. S2D–F; Supp Data S5**). In addition to proliferative genes, TdTom+ nuclei also expressed CM4-related Gene Ontology terms, such as mTORC1 signaling and Myc Targets (**Fig. S2F**), showing that their transcriptional identity extended beyond proliferation. Marker-gene correlation identified CM4 as the neonatal CM state most similar to TdTom+ CMs, followed by CM2, previously defined as proliferating CMs and is hereafter termed proCM (**Fig. S2G**) (*18*). In contrast, TdTom- CMs most closely resembled the predominant CM1 state (**Fig. S2G**). Gene-set enrichment analysis similarly showed strong enrichment of the CM4 program in TdTom+ CMs and of the CM1 program in TdTom- CMs (**Fig. S2H**).

Because proliferation is itself a component of the CM4 program, we next asked whether the similarity between *Acta2*+ CMs and CM4s could be explained simply by increased cell-cycle activity. With proliferation-associated proCM genes included, TdTom+ markers were enriched in both proCM and CM4 populations (**Fig. S2I**). However, after removing proCM-associated genes, TdTom+ markers remained selectively enriched only in CM4s (**Fig. S2J**). Conversely, TdTom- markers were lowest in CM4s and highest in CM1 and CM3, further illustrating TdTom- CM as the baseline mature cell state (**Fig. S2K**). Direct integration further revealed substantial transcriptional overlap between TdTom+ CMs and CM4s (**Fig. S2L**). Together, these analyses establish *Acta2* as a genetic marker that enriches for CM4 cells independent of their proliferative signature.

### Acta2+ cardiomyocytes preferentially contribute to the regenerated myocardium

We next asked whether *Acta2*+ CMs preferentially participate in neonatal heart regeneration. To selectively trace and manipulate these cells, we generated *Acta2^CreERT2^;Tnni3^Dre^;LSL-RSR-TdTomato-DTR* mice (hereafter termed *Acta2-CM-DTR)* (**Fig. 2I**). In this dual-recombinase system, tamoxifen induces TdTomato and the diphtheria toxin receptor (DTR) expression exclusively in *Acta2+* CMs (**Fig. S3A**) (*27, 30, 31*). Labeling at P2 marked approximately 24% of CMs, closely matching the proportion observed using the *Acta2^CreERT2^;Ai75* reporter (**Fig. S3B**). Importantly, this subset of TdTom+ CM was not due to potential variability of *Tnni3^Dre^* activity, as injection of an *AAV-cTnT-Cre* induced ubiquitous TdTom expression across the myocardium (**Fig. S3C**).

To trace the fate of *Acta2*+ CMs following cardiac injury, we adapted an ischemic injury model whereby the left anterior descending artery (LAD) of neonatal mouse hearts is permanently ligated to induce a myocardial infarction (MI) (*32*). We performed MI or sham (a control surgery lacking the LAD suture) on P2 mouse pups and administered tamoxifen one day later, when *Acta2* expression is the highest in CM4 (**Fig. 2J; Fig. S2A**). Three weeks post-MI, analysis of the distribution of TdTom+ CM in the heart revealed a strong enrichment for TdTom+ CM surrounding the fibrotic scar (marked by dense wheat germ agglutinin (WGA) signal (*33*)) (**Fig. 2K**). This enrichment was specific to injured hearts, with a significant increase in both the ratios of pixel area and density of TdTom+ CM in the regenerated area over the remote zone compared to sham controls (**Fig. 2L**). We next asked whether this preferential contribution was associated with increased cell-cycle activity, as our previous *Ai75* snRNAseq results suggest. EdU was administered 5 days after MI to label DNA replication prior to and during the peak of injury-induced CM proliferation (*18*), and hearts were collected one day later (**Fig. 2M**). At this early regenerative stage, TdTom+ CMs were already enriched at the injury border (**Fig. 2N**), with a significantly greater proportion of TdTom+ incorporated EdU as compared to TdTom- CMs (**Fig. 2O, P**), indicating increased cell-cycle activity. Thus, these results demonstrate *Acta2*+ CM4-enriched CMs preferentially localize to regenerating myocardium and display enhanced cell-cycle activity following injury.

### Acta2+ CM4-enriched cardiomyocytes are required for heart regeneration

Having established the contribution of *Acta2+* CMs to the recovered myocardium, we next asked whether they are functionally required during neonatal regeneration. DTR expression in *Acta2-CM-DTR* mice enables selective ablation of labeled CMs following diphtheria toxin (DT) administration (**Fig. 2Q**). DT treatment two days after tamoxifen labeling efficiently depleted nearly all TdTom+ CMs within 24 hours with no overt effects observed (**Fig. S3D**). To distinguish a specific requirement for *Acta2*+ CMs from the nonspecific consequence of removing any CMs of a similar proportion, we established a number matched random-ablation control. In mice lacking *Acta2^CreERT2^*, low-dose *AAV-cTnT-Cre* was used to randomly label approximately 24% of CMs, the same fraction labeled by *Acta2^CreERT2^* at P2, thereby enabling DTR-mediated ablation of an equivalent but randomly selected CM population (**Fig. 2Q; Fig. S3E**). Unlike *Acta2*+ CMs, randomly labeled CMs showed no preferential enrichment within regenerated myocardium following MI (**Fig. S3F, G**), further supporting the unique role of *Acta2+* CM for cardiac regeneration.

Our results show that ablation of either *Acta2*+ or randomly selected CMs in sham hearts did not significantly alter cardiac function compared with non-ablated littermate controls (**Fig. 2R–T**). Following MI, however, selective ablation of *Acta2*+ CMs significantly impaired functional recovery, resulting in reduced left ventricular ejection fraction and increased myocardial fibrosis (**Fig. 2S, U, V**). In contrast, ablation of randomly-labeled CMs did not significantly affect either cardiac function or fibrosis after MI (**Fig. 2T–V**). Thus, the requirement for *Acta2*+ CMs cannot be explained simply by the loss of cardiomyocyte mass but instead reflects a selective regenerative function of this CM4-enriched population.

Together, these findings demonstrate that *Acta2* genetically marks a CM4-enriched cardiomyocyte population that preferentially enters the cell cycle and contributes a significant portion of the regenerated myocardium following ischemic injury, and, unlike an equivalent fraction of randomly selected CMs, is specifically required for neonatal heart regeneration. Given these strong functional results, we have determined the CM4 state is a regeneration-competent CM program, and thus will be hereafter referred to as RegenCM.

### The RegenCM regenerative response integrates unique and temporally dynamic pathways

Having established that *Acta2*+ CM4-enriched CM preferentially contribute to and are required for neonatal heart regeneration, we next sought to define the molecular programs underlying RegenCM (CM4) competence. Since we observed that *Acta2* expression and RegenCM labeling peak 1 day after injury, we focused on the RegenCM transcriptional program at 1-day post-MI as compared to other 1-day post-MI CM, capturing both pre-existing and early injury-responsive features of this state. We identified 1,695 genes significantly enriched in RegenCM compared with other neonatal CM populations (**Supp Data S6**) (*18*). To determine whether the RegenCM state is predominately driven by a proliferative response, as could be suggested by our EdU results, we compared these 1,695 marker genes to that of P1 cycling pH3+ CMs from a recently published study (*34*). Although approximately half of the pH3+ CM markers were also enriched in RegenCM, only just over 6% (108/1695) of the RegenCM-enriched genes were significantly elevated in pH3+ compared with pH3- CMs (**Fig. 3A**). Moreover, the broader RegenCM gene program did not distinguish pH3+ from pH3− CMs (**Fig. 3B**), indicating that cell-cycle activity accounts for only a fraction of the RegenCM state. RegenCM markers were also distinct from CM5, a pathological stress-associated CM state that we previously identified in non-regenerative P8 hearts, with less than 15% overlap between the two (**Fig. 3A; Supp Data S7**) (*18*). Thus, RegenCM cannot be explained simply by proliferation or a generic response to cardiac injury.

**Fig. 3.**
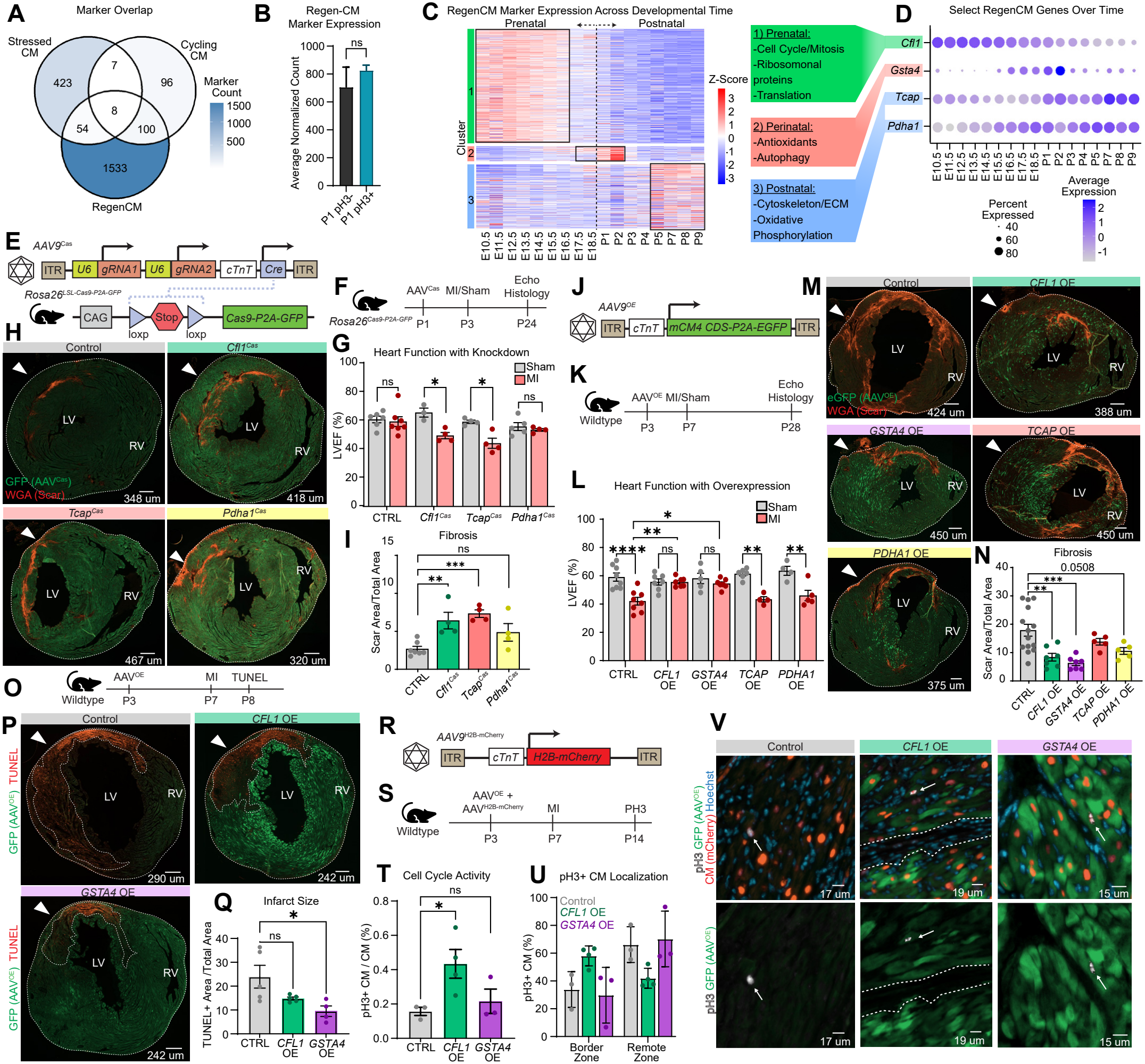
The RegenCM program is both necessary and sufficient for neonatal regeneration. **(A)** Venn diagram of markers from 1) stressed CM (P8 CM5 1 day post-MI versus other P8 CM 1 day post-MI (*18*)), 2) cycling CM (P1 pH3+ CM versus P1 pH3- CM (*34*)), and 3) injured RegenCM (P1 CM4 1-day post-MI versus other P1 CM 1 day post-MI (*18*)). **(B)** Average normalized expression of P1 RegenCM markers 1-day post-MI versus other P1 CM 1-day post-MI in pH3+/pH3- P1 CM (*34*) (n=3). **(C)** Expression of P1 RegenCM markers 1-day post-MI versus other P1 CM 1-day post-MI over time using a scRNAseq dataset of murine heart development (*35*). Hierarchical clustering found prenatal, perinatal, and postnatal gene programs, with gene ontology terms for each found on the right. **(D)** Expression of chosen RegenCM genes over time using dataset from (*35*). **(E)** Schema of the CASAAV (CRISPR/Cas9/AAV-based somatic mutagenesis) system (*41*). *AAV9^Cas^* with two U6-promoter driven guide RNAs against a RegenCM gene of interest and a cTnT-promoter driven *Cre* is injected into the *Rosa26^LSL-Cas9-P2A-GFP^* mouse (*42*). **(F)** Schema to knockdown RegenCM genes with *AAV^Cas^* prior to MI/Sham surgery in regenerative *Rosa26^LSL-Cas9-P2A-GFP^* mice. **(G)** Left ventricular ejection fraction of mice given MI/Sham surgery with Control (AAV vehicle, n: Sham=6, MI=7), *Cfl1^Cas^* (n: Sham=3, MI=4), *Tcap^Cas^* (n: Sham=4, MI=4), or *Pdha1^Cas^* (n: Sham=5, MI=4). **(H)** Immunofluorescent image of the scar (WGA, red) in hearts 3 weeks post P3 MI surgery with RegenCM gene *AAV^Cas^*-mediated knockdown (GFP, green). A white arrowhead indicates the suture position. Heart section is outlined with white dotted line. **(I)** Scar area normalized to the total area in samples from (H) (n: Control=7, *Cfl1^Cas^* =4, *Tcap^Cas^* =4, *Pdha1^Cas^* =4). **(J)** AAV9^OE^ design to deliver cardiomyocyte-specific overexpression of RegenCM genes with eGFP reporter. **(K)** Schema to overexpress RegenCM genes with *AAV^OE^* prior to MI/Sham surgery in nonregenerative wildtype mice. **(L)** Left ventricular ejection fraction of mice given MI/Sham surgery with Control (*AAV-cTNT-Cre*, n: Sham=8, MI=8), *CFL1^OE^* (n: Sham=7, MI=7), *GSTA4^OE^* (n: Sham=5, MI=7), *TCAP^OE^* (n: Sham=6, MI=4), or *PDHA1^OE^* (n: Sham=4, MI=5). **(M)** Immunofluorescent image of the scar (WGA, red) in hearts 3 weeks post P7 MI surgery with RegenCM gene overexpression (GFP, green). A white arrowhead indicates the suture position. Heart section is outlined with white dotted line. **(N)** Scar area normalized to the total area in samples from (M) (n: Control=14, *CFL1^OE^ 1*=7, *GSTA4^OE^*=7, *TCAP^OE^* =5, *PDHA1^OE^* =5). **(O)** Schema to assess TUNEL in wildtype mice given P7 MI surgery and P3 RegenCM gene overexpression. **(P)** Immunofluorescent image of the infarct zone (TUNEL, red, outlined with dotted white line) in hearts 1 day post P7 MI surgery with RegenCM gene overexpression (GFP, green). A white arrowhead indicates the suture position. Heart section is outlined with white dotted line. **(Q)** Infarct area normalized to the total area in samples from (P) (n: Control=5, *CFL1^OE^*=5, *GSTA4^OE^*=4). **(R)** AAV9^H2B-mCherry^ design to deliver cardiomyocyte-specific nuclear mCherry signal. **(S)** Schema to assess pH3 in wildtype mice given P7 MI surgery and P3 RegenCM gene overexpression. **(T)** Percentage of pH3+ CM as compared to all CM in samples from (V) (n: Control=3, *CFL1^OE^*=4, *GSTA4^OE^*=3). **(U)** Percentage of pH3+ CM in border or remote zones (n: Control =3, *CFL1^OE^*=4, *GSTA4^OE^*=3). **(V)** Immunofluorescent image of pH3 (white) in cardiomyocytes (mCherry, red) from hearts 7 day post P7 MI surgery with RegenCM gene overexpression (GFP, green). Nuclei are shown with Hoechst (blue). A white arrowhead indicates the suture position. pH3+ nuclei are provided with and without Hoechst/mCherry signal (white dotted line denotes the infarct zone). **Statistics:** ns > 0.05, \**P* < 0.05, \*\**P* ≤ 0.01, \*\*\**P* ≤ 0.001, \*\*\*\**P* ≤ 0.0001. Statistics used were unpaired, two-tailed t-test (B), one-way ANOVA (G, L), and one-way ANOVA with Dunnett’s multiple comparison correction (I, N, Q, T). **Abbreviations:** AAV-Adeno-associated Virus, CDS-Coding sequence, CM-Cardiomyocytes, D-Day, E-Embryonic Day, KD-Knockdown, LV-Left Ventricle, LVEF-Left Ventricular Ejection Fraction, MI-Myocardial Infarction, OE-Overexpression, P-Postnatal Day, RegenCM-Regeneration-Competent Cardiomyocyte, RV-Right Ventricle.

We next asked whether the RegenCM pathway instead reflects persistence of an embryonic cardiomyocyte state. We examined the developmental expression of RegenCM-enriched genes using published mouse cardiomyocyte transcriptomic data spanning embryonic day 10.5 (E10.5) through P9 (*35*). Hierarchical clustering separated RegenCM-enriched genes into three temporally distinct modules with predominant embryonic, perinatal, or postnatal expression (**Fig. 3C**). The embryonic module was enriched for cell-cycle, mitotic, ribosomal, and translational programs associated with tissue growth, whereas the perinatal module was enriched for antioxidant and autophagic pathways, consistent with adaptation to the abrupt physiological stresses accompanying birth (**Fig. 3C; Supp Data S8**). Interestingly, ∼33% of RegenCM genes belonged to a predominantly postnatal module enriched for oxidative phosphorylation, cytoskeletal organization, and extracellular matrix remodeling. Thus, CM4 does not simply preserve an embryonic or immature CM identity but combines developmental growth programs with perinatal stress adaptation and postnatal metabolic and structural remodeling.

### Distinct RegenCM programs functionally contribute to cardiac regeneration

We next asked whether components of these temporally organized RegenCM programs functionally contribute to cardiac regeneration. We selected four RegenCM marker genes representing distinct modules—*Cfl1, Gsta4, Tcap,* and *Pdha1*—that are expressed in both mouse and human cardiomyocytes (**Fig. 3D; Fig. S4A, B**). *Cfl1 (Cofilin-1)*, enriched in the embryonic module, encodes an actin-depolymerizing factor that regulates actin turnover and cytoskeletal remodeling (*36*). *Gsta4 (Glutathione S-transferase α4)*, whose CM expression peaks during the perinatal period, encodes a detoxifying enzyme that removes reactive lipid aldehydes, including the lipid-peroxidation product 4-hydroxynonenal (4-HNE) (*37*). The role of *Cfl1* and *Gsta4* in heart regeneration is unknown*. Tcap* and *Pdha1* were preferentially expressed postnatally. *Tcap* encodes the sarcomeric protein Telethonin and has been implicated in zebrafish heart regeneration (*69*); however, its function in mammalian heart regeneration is unknown. *Pdha1* encodes a core component of the pyruvate dehydrogenase complex that links glycolysis to mitochondrial oxidative metabolism (*39*). Pdha1 is required for metabolism adaptation in adult hearts after injury, but its role in neonatal heart regeneration is unclear (*40*).

To determine whether these RegenCM genes are required for heart regeneration, we used the Cas9- and AAV-mediated CM-selective somatic mutagenesis system (CASAAV), which allows high-throughput gene knockdown without needing to consider embryonic lethality or complex breeding schemas (*41*). As part of this system, AAV vectors (deemed *AAV^Cas^*) expressing cTnT-driven *Cre* together with gene-specific guide RNAs (gRNAs) were administered to *Rosa26^LSL-Cas9-P2A-GFP^* mice (**Fig. 3E**) (*42*). Upon *AAV^Cas^* injection, Cre induces cardiomyocyte-specific *Cas9* and *GFP* expression and subsequent targeted mutagenesis, leading to gene functional disruption (**Fig. S4C-F**). To study the effect of this system on regeneration, we injected *AAV^Cas^* at P1 and performed MI or sham surgery on *Rosa26^LSL-Cas9-P2A-GFP^* mice at P3 during the regenerative window, and cardiac recovery was assessed using echocardiography and histology 3 weeks later (**Fig. 3F**). Among tested genes, *Cfl1^Cas^* and *Tcap^Cas^* significantly impaired regeneration, with decreased LVEF and increased fibrosis compared to control littermates (**Fig. 3G-I**). In contrast, *Pdha1^Cas^* did not enhance regeneration despite efficient CM transduction (marked by GFP) and reduced transcript abundance (**Fig. S4C-F**). These findings demonstrate that individual components of distinct RegenCM programs, including cytoskeletal and sarcomere regulators, are functionally required for neonatal mammalian heart regeneration while metabolism may remain more plastic.

We next asked whether RegenCM factors could instead enhance repair outside of the normal regenerative window. AAV9^OE^ vectors driving CM-specific expression of *CFL1, GSTA4, TCAP,* or *PDHA1*, each linked to P2A-eGFP, were administered at P3, followed by MI or sham surgery at P7 (**Fig. 3J, K**). At 2E11 vg/kg, these *AAV^OE^* transduced >70% of CMs and produced efficient gene overexpression (**Fig. S4G-J**). Three weeks after injury, *CFL1^OE^* or *GSTA4^OE^* significantly improved left ventricular ejection fraction and reduced myocardial fibrosis compared with control hearts that received *AAV-cTNT-Cre* (**Fig. 3L-N**). In contrast, *TCAP^OE^* and *PDHA1^OE^* did not significantly improve functional recovery, although *PDHA1^OE^* showed a trend toward reduced fibrosis (**Fig. 3M-N**). Thus, whereas multiple RegenCM components are required during neonatal regeneration, select components of the state are also sufficient to enhance repair beyond the normal regenerative window.

The distinct developmental expression and molecular functions of *CFL1* and *GSTA4* suggested that they might enhance cardiac repair through different pathways associated with regenerative competence. Since CFL1 regulates actin dynamics required for cell-cycle progression, whereas GSTA4 detoxifies reactive products of lipid peroxidation, we hypothesized that CFL1 primarily promotes CM proliferation while GSTA4 enhances survival following injury. Supporting this, *GSTA4^OE^* significantly reduced the infarct size measured by TUNEL staining at 1 day post-MI in P7 hearts compared to *AAV-cTNT-Cre* littermate controls, while *CFL1^OE^* didn’t result in significant infarct reduction (**Fig. 3O-P**). We next measured cell-cycle activity by pH3 staining in mouse hearts co-injected with an AAV vector expressing a CM-specific nuclear mCherry (*AAV^H2B-mCherry^*) (**Fig. 3R-S**). Co-localization of pH3 and mCherry identified cell-cycle active CMs, whereas mCherry marked the total transduced CMs. Our results show that *CFL1^OE^* significantly increased the percentage of pH3+ CMs, especially in the border-zone, within 1-week post-MI in P7 hearts compared to *GSTA4^OE^* and *AAV-cTNT-Cre* littermate control hearts (**Fig. 3T-V**). To model a more CM-autonomous cell cycle effect, we created adenovirus to overexpress *CFL1* in primary neonatal CM for EdU incorporation (**Fig. S4K-L**). Infection with *Adeno-CFL1* resulted in significantly more EdU+ CM than *Adeno-LACZ* controls, demonstrating both DNA replication and active mitosis can be driven through *CFL1* overexpression (**Fig. S4M-N**).

Together, these data demonstrate the functional contribution of select RegenCM program components to heart repair. *CFL1* and *TCAP* are required for neonatal heart regeneration, while *CFL1* and *GSTA4* are sufficient to improve repair in an otherwise nonregenerative heart. Mechanistically, this improved repair is through *CFL1-*dependent CM cell-cycle activity and *GSTA4-*mediated CM survival following ischemic injury. Thus, RegenCM regenerative competence emerges from the coordinated integration of multiple molecular programs that support both cardiomyocyte proliferation and adaptation to cellular stress.

### Combinatorial transcription factor expression reactivates the conserved RegenCM program and improves cardiac repair

Having established that the RegenCM state is conserved across regenerative species and that distinct components of their transcriptional program contribute to cardiac repair, we next asked whether this program could be reactivated in regeneration-deficient cardiomyocytes. To identify a shared regulatory framework for this state, we compared enriched markers in mouse RegenCM and human hCM4 cardiomyocytes and identified a core program of 628 conserved genes (**Fig. 4A; Supp Data S9**). This conserved program recapitulated the major biological pathways associated with RegenCMs in both species, including cell-cycle regulation, metabolism, proteostasis, and stress adaptation **(Fig. S5A**). We therefore sought to identify transcription factors (TFs) capable of activating this conserved program in human cardiomyocytes (**Fig. 4B**). To nominate upstream regulators, we analyzed the Transposase-Accessible Chromatin (ATAC)-seq assay of the human neonatal ventricular multiomic dataset (*25*). We identified 1,228 accessible chromatin regions within 10 kilobases (kb) of the transcription start site (TSS) of conserved RegenCM genes (**Fig. 4B**). These peaks were significantly more accessible in hCM4 compared to other hCMs, including the TSS of *NTN1* (*Netrin-1*), a hCM4 gene previously seen to be necessary for cardioprotection during ischemia/reperfusion injury in adult mice (*43*) (**Fig. 4C-D**). Motif enrichment analysis identified TFs whose consensus DNA binding sequences are present at significantly higher frequency at these chromatin regions compared to GC content-matched random background genomic regions and scrambled sequences (**Supp Data S10-11**). Because TFs within the same family share similar motifs, we further prioritized candidate regulators based on their expression in CMs, injury-induced expression changes, and known functions in regeneration-associated pathways (**Fig. 4E, S5B**). This analysis nominated 17 candidate TFs, including *NFE2L1* and *NFYa,* which we previously identified to drive mouse CM4 injury response (*18, 20, 44, 45*), as well as factors known to regulate heart regeneration, such as *HIF1α, MYC,* and *YAP* (*46–48*).

**Fig. 4.**
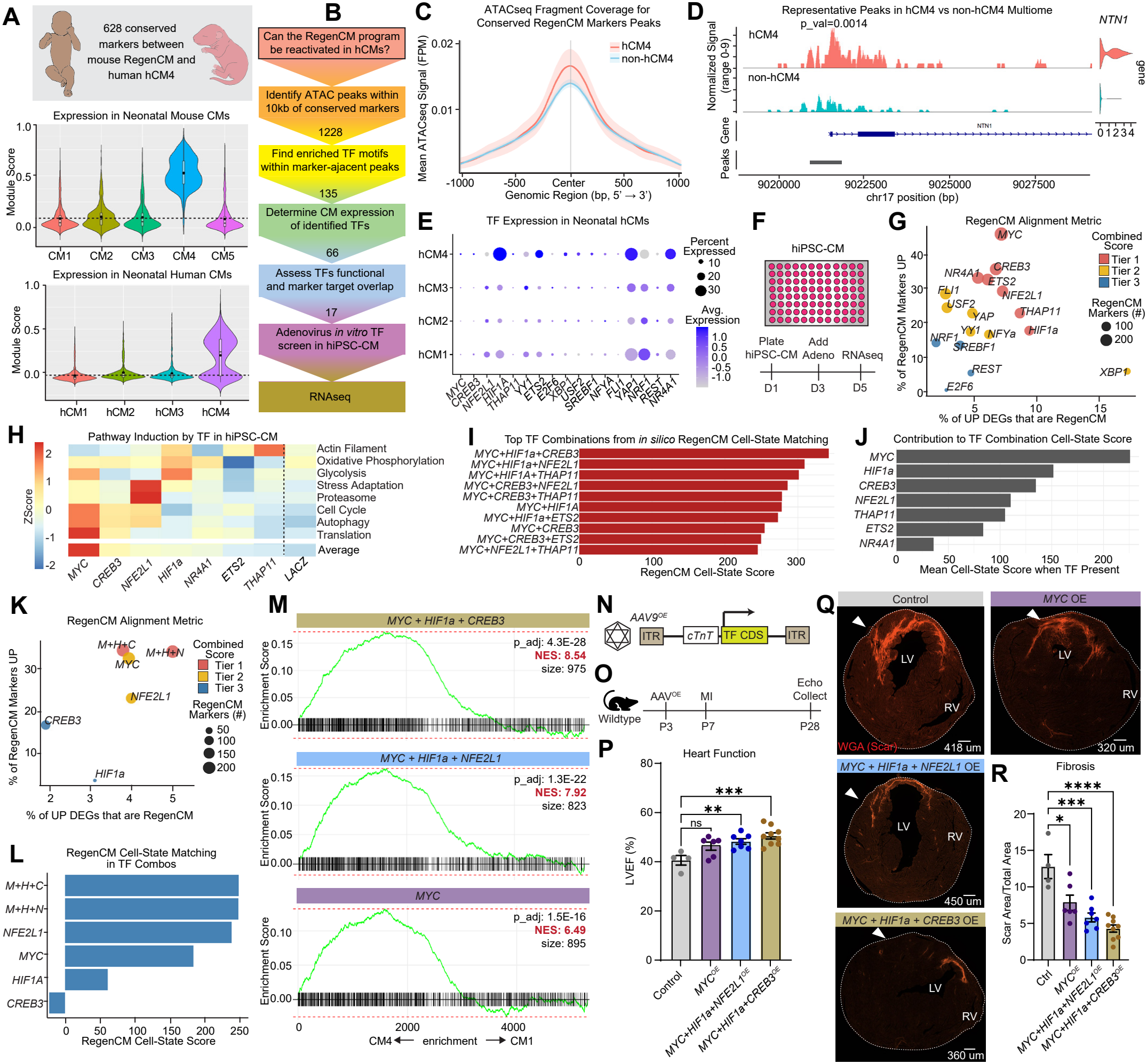
Reprogramming CMs towards a RegenCM fate improves heart repair. **(A)** (Top) Identification of 628 conserved RegenCM markers between human and mouse neonates. Violin plots of module score expression of markers shown in (middle) mouse CMs and (bottom) human CMs. Black dotted line denotes the baseline expression from mCM1/hCM1. **(B)** Flow-chart for identifying and validating upstream RegenCM program regulators. **(C)** Graph showing the mean ATACseq signal (mean fragments per million fragments) for each genomic region along peaks identified near conserved RegenCM markers (n=1228) in hCM4 cells (red) and non-hCM4 cells (blue) from the neonatal hCM multiomic dataset (*25*). Lighter color indicates SEM. **(D)** Representative ATACseq peaks in *NTN1* between hCM4 (red) and non-hCM4 cells (blue). RNA expression is graphed on the right; gene regions and ATAC peaks are graphed on the bottom. **(E)** Dotplot showing expression of chosen 17 TFs in hCMs. **(F)** Schema to overexpress TF and control adenoviruses in hiPSC-CM for bulk RNAseq. **(G)** Scatter plot showing coverage of RegenCM markers, number of RegenCM markers, and specificity to RegenCM markers from RNAseq for each TF in hiPSC-CM. **(H)** Heatmap of Z-scores for upregulation of RegenCM pathways by top 7 TFs in hiPSC-CM. TF are ordered by average induction across pathways, left to right (bottom). **(I)** Best combinations of top 7 TF on RegenCM cell-state induction. **(J)** Mean cell-state score from (I) for each TF if present in combination. **(K)** Scatter plot showing coverage of RegenCM markers, number of RegenCM markers, and specificity to RegenCM markers from RNAseq for each TF combo and single TF controls in hiPSC-CM. **(L)** RegenCM cell-state induction in TF combos and single TF controls. **(M)** Enrichment Plots for RegenCM (CM4) markers using significant markers of each TF combo and single TF controls in hiPSC-CM. **(N)** AAV9 design to deliver cardiomyocyte-specific overexpression of RegenCM TFs. **(O)** Schema to overexpress RegenCM TFs with AAV prior to MI surgery in non-regenerative wildtype mice. **(P)** Left ventricular ejection fraction of mice given MI surgery with overexpression of Control (n=4), *MYC* (n=6), *MYC+HIF1a+NFE2L1* (n=7), or *MYC+HIF1a+CREB3* (n=9) AAV. **(Q)** Immunofluorescent image of the scar (WGA, red) in hearts 3 weeks post P7 MI surgery with RegenCM TF overexpression. A white arrowhead indicates the suture position. Heart section is outlined with white dotted line. **(R)** Scar area normalized to the total area in samples from (O) (n: Control=4, *MYC*=6, *MYC+HIF1a+NFE2L1*=7, *MYC+HIF1a+CREB3*=9). **Statistics:** ns > 0.05, \**P* < 0.05, \*\**P* ≤ 0.01, \*\*\**P* ≤ 0.001, \*\*\*\**P* ≤ 0.0001. Statistics used were Logistic Regression (D), one-way ANOVA with Dunnett’s multiple comparison correction (P, R) and weighted Kolmogorov-Smirnov multilevel split Monte Carlo algorithm adjusted with Benjamini-Hochberg method (M). **Abbreviations:** AAV-Adeno-associated Virus, Adeno-Adenovirus, ATAC-Assay for Transposase-Accessible Chromatin, CDS-Coding sequence, CM-Cardiomyocytes, Ctrl-Control, D-Day, Echo-Echocardiography, hCM-Human Cardiomyocyte, hiPSC-CMs-Human Induced Pluripotent Stem Cell-Derived Cardiomyocytes, LV-Left Ventricle, LVEF-Left Ventricular Ejection Fraction, MHC-MYC-HIF1a+CREB3, MHN-MYC+HIF1a+NFE2L1, MI-Myocardial Infarction, NES-Normalized Enrichment Score, OE-Overexpression, P-Postnatal Day, RegenCM-Regeneration-Competent Cardiomyocyte, RV-Right Ventricle, TF-Transcription Factor.

To systematically evaluate the ability to activate the conserved RegenCM program, we individually overexpressed the 17 TFs in human induced Pluripotent Stem Cell-derived Cardiomyocytes (hiPSC-CM) using adenovirus (**Fig. 4F, S5C-D**). These hiPSC-CM were generated using a stirred suspension bioreactor differentiation and maturation protocol, previously shown to produce predominantly ventricular-identity cardiomyocytes with improved purity and maturity (*49*). Following TF overexpression, we performed RNA-seq and evaluated the fraction of conserved RegenCM genes induced by each TF and the fraction of all induced genes belonging to the conserved RegenCM program (**Fig. 4G**, **Supp Data S12**). These complementary metrics assessed the extent and specificity for RegenCM program activation. This screen identified seven leading candidates: *MYC, CREB3, NR4A1, ETS2, NFE2L1, THAP11*, and *HIF1α,* with the highest combined activation score over 150 (top tier: > 150; middle tier: 60-150; bottom tier: < 60) (**Fig. 4G, see Methods**). Because the RegenCM program comprises multiple molecular programs (**Fig. 3C**), we next examined whether these seven TFs activated conserved RegenCM genes that belong to specific pathways (**Fig. 4H, S5E**). Among these factors, *MYC* induced the broadest range of pathways, including glycolysis, ribosome biogenesis/translation, autophagy, and cell cycle. In contrast, *NFE2L1* preferentially activated autophagy, stress adaptation, and proteasomal pathways, whereas *HIF1α* induced actin filament regulation, oxidative phosphorylation, and glycolysis (**Fig. 4H**). Thus, individual TFs activated overlapping but distinct components of the RegenCM program, suggesting that combinatory regulation might more effectively reconstruct this multi-modular state.

We therefore designed an *in-silico* model to predict the effects of combining up to three of the seven leading TFs, taking into consideration the trade-off of total AAV volume and maximum factor overlap per cell. Rather than only relying on the number of RegenCM genes induced, this analysis incorporated the direction and magnitude of transcriptional changes of RegenCM genes to estimate the extent of cell-state reconstruction (**Fig. 4I**). This revealed a clear preference for a combination of *MYC* with *HIF1a*, with the addition of either *CREB3* or *NFE2L1,* towards the highest cell-state matching score (**Fig. 4J**). Notably, *CREB3* and *NFE2L1* are both ER-bound transcription factors that contribute to stress adaptation, although through different pathways: *CREB3* primarily responds to misfolded proteins as part of the unfolded protein response (*50*), whereas *NFE2L1* responds to proteasome and oxidative stress (*44*), providing a potential basis for their complementary effects alongside *MYC* and *HIF1α*.

We experimentally tested these computational predictions by co-expressing *MYC, HIF1a* and *NFE2L1* (referred to as MHN) and *MYC, HIF1a,* and *CREB3* (referred to as MHC) in hiPSC-CM (**Fig. S5F-G**). Both combinations outperformed individual TFs in measures of conserved RegenCM-program activation and transcriptional state similarity (**Fig. 4K-L**). Between the combinations, MHC had a stronger RegenCM enrichment score than MHN, consistent with its predicted ranking (**Fig. 4M, S5H**). We also explored the potential interactions underlying the enhanced activity of MHC. Previous work has suggested that MYC-driven cardiac proliferation may become limited during maturation by downregulation of *Cyclin T1* (*CCNT1*), a component of the transcription elongation factor b (P-TEFb) complex (*51*). Interestingly, *CREB3* overexpression increased *CCNT1* expression in our dataset (**Fig. S5I**), raising the possibility that *CREB3* enhances MYC-dependent transcriptional activity through regulation of this pathway. These results demonstrate that combining TFs with complementary transcriptional activities can more effectively reconstruct the conserved RegenCM program than individual regulators alone.

Finally, we asked whether combinatorial activation of the RegenCM program would improve cardiac repair beyond the neonatal regenerative window. We generated cardiomyocyte-targeted AAV vectors to overexpress the two TF combinations (*MYC+HIF1α+CREB3* and *MYC+HIF1α+NFE2L1*) in the heart followed by MI at P7, when the mouse heart has largely lost its regenerative capacity (**Fig. 4N-O, S5J-K**). At three weeks post-MI, both TF combinations significantly improved left ventricular ejection fraction as compared to control *AAV-cTNT-Cre* littermates (**Fig. 4P**). Though *MYC* overexpression alone also improved cardiac function, consistent with previous findings (*46*), both MHN and MHC overexpression produced a greater reduction in fibrosis (**Fig. 4Q-R**). These findings indicate that combinatory TF can improve cardiac repair beyond the normal regenerative window and suggest that activating complementary components of the RegenCM program may provide benefits beyond those achieved by *MYC* overexpression alone.

## Discussion

Regeneration of tissues lacking dedicated stem cells relies on the ability for cells to undergo dedifferentiation, proliferation, and subsequent redifferentiation to restore lost tissue. However, why some differentiated cells possess regenerative competence while others do not, and whether this ability is associated with specialized cellular states, remain unclear. The neonatal mammalian heart provides a powerful model to address this question, as it regenerates through proliferation of pre-existing CMs rather than dedicated stem or progenitor cells (*7, 31*), yet rapidly loses this capacity after birth (*6*). Through cross-species transcriptomic comparisons, genetic lineage tracing, and selective cell ablation, we identify an evolutionarily conserved, functionally specialized CM state, termed RegenCM, that preferentially contributes to and is required for neonatal heart regeneration. Notably, selective ablation of RegenCM-enriched CMs impaired regeneration, whereas ablation of an equivalent number of random CMs did not, demonstrating that CMs are not functionally equivalent in their regenerative potential. Thus, although stem-cell independent regeneration arises from pre-existing differentiated cells, their ability to restore damaged tissue may depend on specialized, inducible cellular states that confer regenerative competence.

Our identification of RegenCM-associated transcriptional programs across evolutionarily close and distant vertebrates suggests that this regenerative competence may be governed by shared molecular principles. By comparing adult *Mus* and *Acomys* CMs, we found the RegenCM program is not only enriched in the regenerative adult *Acomys* CMs, but accounts for the majority of the transcriptional difference between adult *Acomys* and *Mus* CM cell states. Similarly, adult regenerative zebrafish CMs both highly express the RegenCM program (as compared to the less regenerative Medaka fish) and upregulate RegenCM genes during active regeneration at the cardiac blastema. Whether this indicates the RegenCM cell state is truly ancient (having evolved in a common regenerative ancestor and selectively preserved in modern species that have regenerative ability) or instead arises through convergent evolution across the phylogenetic tree warrants future study.

The discovery of a hCM4 population in human neonatal myocardial samples indicates an even greater mammalian conservation and transient human capacity for cardiac repair that may underlie the reported cardiac plasticity in neonatal patients (*52*). The decline of hCM4 after 2 months of age may have implications for determining the optimal timing of surgical intervention in patients with structural congenital heart disease (CHD) (*53*). This remains a complex clinical decision, requiring a balance between intervening before progressive cardiac dysfunction and delaying surgery until patients are stable enough to tolerate the procedure (*54*). Although critical CHD surgeries are often performed during the neonatal period out of necessity, the optimal timing of other procedures remains uncertain. While the relationship between hCM4 abundance and the outcome from surgical recovery remains to be established, understanding whether this transient cellular state influences myocardial adaptation to injury could aid this decision and inform future treatment of pediatric cardiac diseases (*8*).

To establish the regenerative contribution of RegenCMs *in vivo*, we employed two complementary lineage-tracing mouse models to selectively label neonatal CMs expressing *Acta2*, an immature cardiomyocyte marker associated with the RegenCM state (*20, 26, 55*). snRNA-seq confirmed that *Acta2*+ CMs were significantly enriched for the RegenCM transcriptional program, and the abundance of these cells declined rapidly after birth, paralleling the developmental loss of RegenCMs. Following neonatal MI, *Acta2*-lineage CMs rapidly accumulated in the injury border-zone, increased their cell cycle activity and ultimately became enriched in the regenerated myocardial region. These observations raise the question of how RegenCM-enriched CMs accumulate near the injury. Three possible mechanisms may contribute to this spatial distribution: 1) selective proliferation of pre-existing RegenCMs (supported by increased EdU incorporation), 2) migration of pre-existing RegenCMs toward the injury, or 3) acquisition of the RegenCM state by border-zone CMs in response to injury-induced cues. Although migration cannot be excluded, architectural constraints by the structural organization of the postnatal myocardium make it less likely (*56*). Furthermore, while RegenCM present border-zone enrichment within 3 days of injury (*20*), they do not have significant cell cycle activity until 3 days post-MI (*18*), suggesting that proliferation of pre-existing RegenCMs alone cannot fully explain this spatial response (*57*). These findings indicate a duo-activation model, whereby both a baseline nascent population of RegenCM and injury-induced new RegenCM collectively contribute to regeneration. Future studies delineating the relative contributions of pre-existing and newly-programmed RegenCM will provide important insights into how regenerative competence is established following injury and why this capacity is lost during postnatal development. Likewise, the interplay between the intrinsic RegenCM program and extrinsic factors, such as the immune injury-response, in eliciting a pro-regenerative microenvironment will be a critical dynamic for further investigation.

The loss of mammalian cardiac regenerative capacity after birth has previously been associated with CM cell-cycle withdrawal and maturation (*58*), leading to extensive efforts to restore regeneration by stimulating proliferation or reversing CM developmental maturation (*8, 59, 60*). However, successful tissue regeneration requires more than cell division, as regenerating CMs must survive injury, adapt to metabolic and mechanical challenges, and ultimately restore functional myocardium. Our findings suggest that regenerative competence in CMs is not simply an immature or proliferative phenotype, but a specialized cellular state integrating multiple complementary functions. Although RegenCMs exhibit elevated cell-cycle activity, their transcriptional identity is distinct from both proliferating and pathological stressed CM states, qualifying a true regenerative state irrespective of continued growth (*11, 61*). We delineated the RegenCM program into six functional modules: cell-cycle regulation, ribosome biogenesis/translation, metabolism, proteostasis/autophagy, stress adaptation, and cytoskeletal/structural remodeling. Interestingly, the activity of these programs exhibits distinct developmental trajectories. We show that the proliferative and translational programs are predominantly expressed during embryonic development, while antioxidant and autophagic pathways become prominent during the perinatal transition. Notably, approximately one-third of RegenCM-enriched genes are preferentially expressed postnatally, including genes involved in oxidative phosphorylation, cytoskeletal organization, and extracellular matrix remodeling. This temporal organization challenges the notion that regenerative competence primarily reflects persistence or reactivation of an embryonic CM state. Instead, RegenCMs appear to combine developmental growth programs with adaptive and maturation-associated regulation, suggesting that regenerative competence requires a coordinated balance between cellular plasticity and functional specialization.

Our gene functional studies further support this multimodular property of regenerative competence. We identified distinct RegenCM-associated factors that contribute to cardiac repair through complementary mechanisms. CFL1, an actin-remodeling protein, promotes CM cell-cycle activity, consistent with the importance of actin depolymerization and cytoskeletal remodeling during cardiac regeneration (*62–64*). In contrast, GSTA4 enhances CM survival following ischemic injury, consistent with its established role in detoxifying 4-hydroxynonenal (4-HNE) resulting from hypoxia-induced lipid peroxidation (*37, 65–67*). TCAP, a sarcomeric protein associated with cardiomyocyte maturity and maintenance, has previously been implicated in zebrafish heart regeneration, with enhanced border-zone expression 3 dpi (*17, 38, 68–70*). The requirement, but not sufficiency of TCAP for regeneration suggests TCAP plays a role in re-differentiation after CM regeneration, supporting a balanced contribution of CM maturation with dedifferentiation during successful myocardial repair. Importantly, each of these Regen-CM-associated factors differ in their necessity and sufficiency for cardiac repair, indicating that individual components of the RegenCM program are not functionally interchangeable. Together, these findings suggest that regenerative competence emerges from the coordinated activities of multiple molecular programs supporting cellular resistance, proliferation, and functional adaptation.

Despite substantial advances in cardiac regenerative medicine, few approaches have translated into effective therapies (*59, 60*). Our identification of a conserved, multimodular RegenCM state suggests an alternative to targeting individual regenerative pathways by reconstructing the coordinated molecular programs that naturally support tissue regeneration as seen in established regenerative species. By integrating conserved RegenCM gene expression signatures with chromatin accessibility data from human CMs, we identified candidate transcriptional regulators of the RegenCM program. These included MYC, HIF1α, CREB3, and NFE2L1, which have all previously been implicated in cardiac repair and cellular stress responses (*20, 44, 46, 47, 50*), but their potential to coordinately activate a broader regenerative program such as the RegenCM state has not been explored. Our findings demonstrate that these factors activated overlapping but largely distinct functional modules, suggesting that the RegenCM state is governed by the coordinated activity of multiple transcription factors rather than a single master regulator. Consistent with this model, combinations of MYC and HIF1α with either CREB3 or NFE2L1 more effectively activated the conserved RegenCM transcriptional program in human CMs than individual factors. These combinations also improved cardiac function and reduced fibrosis following injury in mice beyond the neonatal regenerative window. The greater reduction in fibrosis compared with MYC alone suggests that coordinated activation of complementary programs may provide reparative benefits beyond proliferative stimulation. Although the molecular interactions among these factors underlying these effects remain to be fully defined, along with how complete the reprogramming is within the *in vivo* space, our findings demonstrate the potential of combinatorial transcriptional regulation to reconstruct key features of a naturally occurring regenerative state.

These findings also provide potential insights into how the RegenCM state may be activated in response to injury during regeneration. The injury border zone is characterized by profound changes in oxygen availability, mechanical forces, and cellular stress (*71*), which may provide distinct signals for activating complementary RegenCM programs. Hypoxia following injury rapidly stabilizes HIF1α, which could in turn promote metabolic reprogramming and stress adaptation in CMs adjacent to the ischemic injury (*72*). Similarly, altered mechanical forces resulting from the Loss of Neighbor (LON) effect on border-zone CMs may activate MYC-associated pathways that support cell-cycle activity and ribosome biogenesis (*71, 73, 74*). In parallel, damage-associated molecular patterns (DAMPs) and proteotoxic stress arising from injured tissue can activate inflammatory and unfolded protein responses (*75–77*), potentially engaging stress-responsive regulators such as CREB3 and NFE2L1 to maintain proteostasis to support cell survival (*44, 50*). Together, these distinct injury-associated signals may converge to activate complementary components of the RegenCM program at the injury-bordering tissue. Interestingly, developmental changes in these environmental cues may also contribute to the postnatal loss of regenerative competence, as well as resolution of wound repair. The transition from the relatively hypoxic fetal environment to increased oxygen availability after birth (*78*), together with rising hemodynamic load and progressive CM structural maturation (*79*), alters the transcriptional and proteomic activity of HIF1α-, MYC-, and stress-responsive pathways (*80–82*). Thus, the postnatal decline of RegenCMs may reflect not only developmental changes in intrinsic CM identity but also changes in the environmental signals that support or induce this state. Similarly, resolution of the ischemic injury (including restored mechanical and oxygen states) could diminish the activity of RegenCM regulators, aiding the natural decline of the RegenCM state as they transition towards a matured CM state. Although these proposed mechanisms require further investigation, they raise the possibility that regenerative competence is dynamically regulated through the integration of multiple injury- and development-associated signals. Understanding how these signals converge on the RegenCM program may reveal further opportunities to restore endogenous regenerative competence in the adult heart.

In conclusion, our findings establish regenerative competence as a conserved, functionally specialized, and experimentally manipulable property of differentiated cardiomyocytes. They suggest that successful regeneration depends not simply on reversing cellular maturation or stimulating proliferation, but on coordinating the molecular functions required for tissue restoration, providing a framework for understanding and potentially restoring stem-cell-independent regeneration.

## Supporting information

Supplemental Figures with Captions

## Acknowledgments

We would like to thank the Animal Resources at Children’s Hospital (ARCH) for their care of the mice, the Flow Cytometry Research lab at Boston Children’s Hospital (BCH) for assisting flow cytometry, Dr. Bin Zhou at Shanghai Institutes for Biological Sciences, Chinese Academy of Sciences for sharing *Tnni3^Dre^* and *LSL-RSR-TdTomato-DTR* mice, and Dr. Fu Xing at Louisiana State University for sharing the *Acta2^CreERT2^* mouse line. We would like to thank Durgesh Bonde and Olivia Alderfer for hiPSC-CM generation. We also thank Dr. Qing Ma (BCH) and Dr. Ngoc Uyen Nhi Nguyen at the University of South Florida for technical consultation on echocardiography and neonatal cardiac injury and Dr. Dogacan Yucel for discussions and sharing published sequencing datasets. We thank Dr. Nikoleta Pavlaki and Dr. Vassilios Bezzerides for their technical consultation on Langendorrf perfusion and discussions. We thank Dr. Meraj Neyazi and Dr. Sarah Morton for their discussions. We thank Dr. Lakindu Pathira Kankanamge, Damian Kim, and Nathan Jeffries for their technical assistance. We thank Ashley Seifert and Mike Adams for their contribution to the snRNA-seq analysis of the *Acomys* samples. The authors reviewed and take full responsibility for the final content of the manuscript.

## Funding

National Institutes of Health R00 grant HL153683 (MC)

National Institutes of Health R01 grant HL178519 (MC)

National Institutes of Health T32 training grant T32HL007572 (KB)

Harvard Medical School LaDue graduate research fellowship (ETP)

American Heart Association predoctoral fellowship 25PRE1374542 (HA)

National Institutes of Health R25 grant HL121029-10 (KH)

National Institutes of Health R01 grant 5R01HL176663 (CGB)

VA Merit I01CX002684-01 (AA-L)

National Institutes of Health R61/R33 grant 1R61HL177474-01 (AA-L)

National Institutes of Health R01 grant 1R01HL181954 (AA-L)

Mathers Foundation grant (AA-L)

University of Kentucky CCTS pilot grant (AA-L)

AHA Postdoctoral Fellowship 26POST1549218 (RL-S)

AHA Postdoctoral Fellowship 25POST1361451 (AA)

AHA Career Development Award 26CDA1597321 (PS)

## Author contributions

Conceptualization: KB, MC

Formal Analysis: KB, ETP, MC

Investigation: KB, ETP, DL, HA, KH, MC

Visualization: KB, ETP, MC

Resources: KB, ETP, HA, MAT, HMY, AA, PS, RL-S, JC, SPS, CKC, CS, CES, JGS, AA-L, CEB, CGB, WTP, MC

Writing – original draft: KB, MC

Writing – Review & Editing: KB, MC

Project Administration: MC

Funding acquisition: MC Supervision: MC

## Data, code, and materials availability

All data are available in the main text or the supplementary materials. Raw single nucleus, multiome, and bulk RNAseq datasets generated during this study are available with request. The neonatal mouse snRNAseq dataset of regeneration is available at GSE130699. The adult mouse snRNAseq dataset is available at GSE281772. The adult zebrafish snRNAseq dataset used to compare to mouse samples is available at GSE279845. The comparison between zebrafish and medaka scRNAseq dataset is available at GSE262689. The zebrafish regeneration stereo-seq dataset is available from their public website (https://db.cngb.org/stomics/zebrafish_VRH/). The embryonic to neonatal mouse cardiomyocyte scRNAseq dataset is available from GSE193346. The pH3+ vs pH3 P1 RNAseq dataset is available from GSE293289. This study did not generate original code. See methods for published packages and analysis parameters used in this paper. Other materials generated in this study are available upon request.

## List of Supplementary Materials

Materials and Methods

Figs. S1 to S5

Tables S1 to S3

Supplemental Data Files S1 to S13

