## Supplemental materials for "An Evolutionarily Conserved Cardiomyocyte State Enables Heart Regeneration"

### Materials and Methods:

#### Animals

*Mice*: All mouse work described in this manuscript has been approved and conducted under the oversight of the Boston Children’s Hospital Institutional Animal Care and Use Committee (Protocol number: 00002604). Mice were housed in an AAALAC-accredited animal facility in Boston Children’s Hospital with a 12 h light/dark cycle, temperature of 21 ± 2 °C and humidity of 50 ± 10%. Mouse health was assessed daily by full-time veterinary staff, and housed in groups of a maximum of five per cage with *ad libitum* access to water and breeder diet food. ARRIVE guidelines were followed. All strains of mice are kept on a C57BL/6 background, and consist of $Acta2^{CreERT2}$ (*27*), $Tnni3^{Dre}$ *(83)*, *LSL-RSR-TdTomato-P2A-DTR (30)*, *Ai75* (fls-nls-TdTomato) (*28*), and $Rosa26^{LSL\text{-}Cas9\text{-}P2A\text{-}GFP}$ (*41*). The $Acta2^{CreERT2}$;*Ai75,* $Acta2^{CreERT2}$;$Tnni3^{Dre}$*;LSL-RSR-TdTomato-P2A-DTR* and $Tnni3^{Dre}$*;LSL-RSR-TdTomato-P2A-DTR* lines were created by interbreeding the individual alleles and then maintaining as a stable line. Mouse lines are genotyped and every generation/experiment. The sex and age of animals are specified in each experimental section, as applicable. To label the $Acta2^{CreERT2}$ allele in adult mice, Tamoxifen (Sigma Aldrich, T5648) was dissolved in food-grade oil (Sigma Aldrich, C8267) at 10 mg/ml and provided by intraperitoneal injection (200 ul). In neonatal mice, 4’-hydroxy Tamoxifen (OH-Tam, Cayman Chemical Co, 19519) was dissolved in food-grade oil (Sigma Aldrich, C8267) and provided by intraperitoneal injection at 17mg/kg body weight.

*Zebrafish:* Zebrafish protocols (*84*) were approved by the Institutional Animal Care and Use Committee (IACUC) of Boston Children’s Hospital and conformed to the Guide for the Care and Use of Laboratory Animals (*85*) (Protocol number: 00002533). Zebrafish used in this study were 7-month-old *Tg(myl7:dsRed2-nuc)* animals of both sexes (*86*).

#### Genetic cell labeling and ablation

Cell ablation in mouse lines housing the $Acta2^{CreERT2}$;$Tnni3^{Dre}$*;LSL-RSR-TdTomato-P2A-DTR* alleles was performed using Diphtheria Toxin (Sigma Aldrich, D0564). Briefly, neonatal pups were injected with OH-Tam at P3 as described above (Animals) to express the diphtheria toxin receptor. Diphtheria Toxin was then diluted to 10 ng/ul in sterile water and injected intraperitoneally two days later at P5 at 12.5ng/g body weight. For validation, hearts were collected five days later at P10, cryosectioned and assessed for TdTomato signal. For randomized labeling of cardiomyocytes, P2 pups lacking the $Acta2^{CreERT2}$ allele were injected with 4E10 genome particles of *pAAV-cTNT-Cre* subcutaneously, followed by an equivalent injection of OH-Tam at P3 as the experimental group.

#### Heart Injury Surgical Procedures

*Mice:* Myocardial infarction surgery was performed on P2-P8 neonatal mice as previously described (*6, 32, 87*). Briefly, pups had a small amount of 2.5%/2.5% Lidocaine/Prilocaine Cream, USP (Padagis, NDC 0574-2042-30) swabbed to the site of incision, followed by being wrapped in gauze and anesthetized by hypothermia on an ice bed. Following aseptic skin preparation with alternating 70% Ethanol and Betadine, an incision at the left side of the chest at the $4^{th}$ to $5^{th}$ intercostal space was made, followed by blunt dissection of the intercostal muscles to access the chest cavity to the heart. A non-absorbable 6.5mm Round Bodied polypropylene suture (DemeTECH, PM69800,65G0P, 8-0) was used to ligate the LAD coronary artery at 1 mm below the tip of the left atrial appendage. Ribs and muscles were then closed using an absorbable 6.5mm Micropoint Curved Spatula polyglactin 910 suture (DemeTECH, G18800,65G7P, 8-0), and skin closed with veterinary-grade glue (3M Vetbond, 1469SB). Pups were revived on a heating pad and monitored closely for 1-2 weeks following injury. For sham surgery, all above procedures are the same except no ligation is made.

*Zebrafish:* Cardiac apex amputation surgery was performed on 7-month-old *Tg(myl7:dsRed2-nuc)* (*86*) zebrafish as described (*88*). Briefly, zebrafish were anesthetized in 0.02% tricaine solution and transferred to a wet operation sponge ventral side up. A small slit between the gills was made to reveal the ventricle. Forceps were inserted into the pericardial cavity to grip the ventricular apex while 20% of the ventricular apex was resected. Bleeding was controlled with absorbent paper, and the heart was allowed to retract naturally. The incision was closed using tweezers and the animal was allowed to recover in a designated recovery tank. Continuous gill irrigation via transfer pipette was performed until autonomous swimming was resumed.

#### Transthoracic Echocardiography

Two-dimensional transthoracic echocardiography was performed on anesthetized adult mice (>P21) as previously reported (*20*). Briefly, mice were anesthetized with 3% isoflurane (Pivetal, 46066-115-04) and placed on a heated stage for imaging with a nose-cone set to 1.5% isoflurane. Hair was gently removed and ultrasound gel was placed on the mouse for the duration of imaging with the VisualSonics Vevo 2100 imaging system. Both the M-mode and B-mode of the left ventricular long axis was captured, and the ejection fraction (EF) was calculated using averaged measurements of the end diastole (LVIDd) and end systole (LVIDs) with the Vevo Labs Software. Mouse genotype/condition was blinded during both data collection and analysis.

#### Neonatal cardiomyocyte isolation, culture and assays

*Isolation and Culture:* Neonatal ventricular mouse cardiomyocytes were isolated from P1-P2 as previously described (*44*). A pool of wildtype C57BL/6 hearts from both female and male littermates (approximately 6-8 pups) were digested using Hanks Balanced Salt Solution (Sigma Aldrich, H6648) with 20mM HEPES (Sigma Aldrich, H4034) / 1.75 mg/mL Trypsin (Gibco, 27250018) and plated in DMEM (Corning, 10-013-CM) with 1% Penicillin-Streptomycin (P/S) (Corning, 30-002-Cl) and 10% fetal bovine serum (FBS) (Sigma Aldrich, 12306C) on an uncoated cell culture dish for 1 hour. Unattached cells were then collected, enriching for cardiomyocytes over adherent cell types such as fibroblasts and endothelial cells. Cardiomyocytes were then plated at a density of 40,000 cells/well in a 0.1% gelatin-coated (Sigma-Aldrich, G9391) 96-well plate and maintained in DMEM with 1% P/S and 10% FBS for 24 hours.

*Adenovirus Proliferation Assay:* One day after plating, 4 ul/mL of *Adeno-CFL1* or 5 ul/mL *Adeno-LACZ* was added to the cells in DMEM/199 medium (Gibco, 11150-059) (3:1) with 1% P/S and 3% FBS for 24 hours. The next day, 10µM 5-ethynyl-2-deoxyuridine (EdU) (Lumiprobe, 10540) was added to the cells in fresh DMEM/199 medium (3:1) with 1% P/S and 3% FBS and adenovirus at the same concentration as the previous day. Cells were washed with 1xPBS and fixed with 4% paraformaldehyde (PFA, EMS 15710) for 10 minutes 24 hours later. An immunofluorescence assay was then performed to visualize the cardiomyocytes using Mouse anti-cTNNT (1:250; Invitrogen, MA5-12960), Goat anti-Mouse (Invitrogen, A21121), and Hoechst 33342 (BD Pharmingen, 561908) in blocking solution (1xPBS with 5% bovine serum albumin (BSA) (Alfa Aesar, J64944-22)). To visualize EdU, an EdU Click-It reaction was performed using 0.5 mg/mL $CuSO_4$ (Lumiprobe, 10050), 20mg/mL ascorbic acid (Lumiprobe, 12050) and 0.8uL/mL of 10 mM sulfo-Cyanine5 azide (Lumiprobe, B3330). Fluorescence was visualized and analyzed on the ImageXpress Pico Automated Cell Imaging System (Molecular Devices).

*Tamoxifen and AAV Assay:* For tamoxifen labeling, neonatal P3 mice housing the $Acta2^{CreERT2}$;$Tnni3^{Dre}$*;LSL-RSR-TdTomato-P2A-DTR* alleles were injected with OH-Tam as described above (Animals). For randomized labeling, neonatal P2 mice were injected with 4E10 viral particles of *pAAV-cTNT-Cre* as described above (animals). Hearts were then isolated at P5 using the procedure above (Isolation and Culture). One day after plating, cells were given DMEM/199 medium (Gibco, 11150-059) (3:1) with 1% P/S and 3% FBS for 24 hours. Cells were washed with 1xPBS and fixed with 4% paraformaldehyde for 10 minutes 24 hours later. An immunofluorescence assay was then performed to visualize the cardiomyocytes using Rabbit anti-cTNNI (Abcam, AB470003), Goat anti-Rabbit 488 (Invitrogen, A11008) and Hoechst 33342 (BD Pharmingen, 561908) in blocking solution (1xPBS with 5% bovine serum albumin (BSA) (Alfa Aesar, J64944-22)). Images were acquired and analyzed on the ImageXpress Pico Automated Cell Imaging System (Molecular Devices).

#### Adult mouse cardiomyocyte isolation

Adult mice housing the $Acta2^{CreERT2}$;$Tnni3^{Dre}$*;LSL-RSR-TdTomato-P2A-DTR* or $Acta2^{CreERT2}$;*Ai75* alleles were injected with Tamoxifen as described above (Animals) and then euthanized one week later. Cardiomyocytes were isolated as previously described (*89*). Briefly, hearts were extracted quickly following euthanasia and hung retro-aortically on a pre-heated, 37°C Langendorff apparatus. Hearts were perfused with pre-heated calcium-free Tyrode’s buffer (120 mM NaCl (Alfa Aesar, J61807-AK), 4mM KCl (Sigma Aldrich, P9541), 0.33 mM $NaH_2PO4$ (Sigma Aldrich, 71500), 1 mM $MgCl_2$ (Thermo Scientific, J62411), 10 mM glucose (Sigma Aldrich, G5767), 5 mM Taurine (Sigma Aldrich, T0625), 10 mM HEPES (Thermo Scientific, 15630080), 10 mM BDM (Cayman, 20828), adjusted pH to 7.4), followed by 1 mg/mL collagenase type II (Invitrogen, 17101-015) in Tyrode’s buffer. Hearts were perfused with collagenase solution until pressure dropped below 5mmHg, then diced with scissors and triturated with a wide bore pipette tip in ice-cold Kruftbruhe (KB) solution (70 mM potassium aspartate (Sigma Aldrich, A6558), 40 mM KCl, 15 mM HEPES, 5 mM BDM, 15 mM $KH_2PO4$ (Sigma Aldrich, P5655), 10 mM glucose, 10 mM taurine, 0.5 mM EGTA (Sigma Aldrich, E0396), 10 mM sodium pyruvate (Thermo Scientific, 11360070), 0.5% BSA, adjusted pH to 7.4). Cells were passed through a 100 µm nylon cell strainer and centrifuged 300xg for 1.5 minutes and resuspended in 4% PFA in KB solution for 10 minutes. Cells were then centrifuged again for 300xg, 2 minutes and resuspended in cold 1xPBS. Hoechst 33342 was added 1:2000, and cells were mounted in 50:50 1xPBS:VectaShield Antifade Mounting medium (Vector Laboratories, H-1700-10) on glass slides and imaged/analyzed on the ImageXpress Pico Automated Cell Imaging System (Molecular Devices). Cell shape and size was assessed to ensure only intact cardiomyocytes were counted.

#### Generation of Adenoviruses

Adenoviruses were generated using the Adeno-X Adenoviral System 3 (Clontech, 632267) as previously described (*20, 44*). Coding sequences for *β-galactosidase (LACZ),* human *CFL1, CREB3, E2F6, ETS2, FLI1, HIF1α, MYC, NFE2L1, NFYα, NR4A1, NRF1, REST, SREBF1, THAP11, USF2, XBP1, YAP*, and *YY1* were cloned into the pAdx-CMV vector containing a dsRed sequence. Adenoviruses were generated by transfecting the mammalian packaging cell line Adeno-X 293 (Clontech Laboratories, 632271) with PacI-linearized recombinant adenoviral plasmids. Primary lysates were used to re-infect Adeno-X 293 cells and amplify the titer per manufacturer instructions. Adeno-X 293 cells were routinely kept at low passage and checked for Myocoplasma through PCR (ABM, G238). To validate adenovirus efficacy, virus was added to isolated primary neonatal cardiomyocytes as described above (Neonatal cardiomyocyte isolation, culture and assays), red fluorescence was monitored and qPCR was performed as described below (Quantitative Real-Time qPCR Analysis).

#### Generation of Adeno-associated viruses

*Vector Creation:* Cardiomyocyte-specific overexpression vectors were cloned by replacing the iCre:IRES:TdTomato sequence in the *pAAV-cTNT-iCre* vector with the coding sequences for human *CFL1*, *GSTA4*, *PDHA1*, and *TCAP*. *pAAV-cTNT-iCre* was a gift from William Pu (Addgene plasmid #69916, RRID:Addgene_69916). A P2A-eGFP was added immediately after the gene coding sequences. For the CASAAV system, sgRNA sequences were chosen and inserted into the *AAV-U6gRNA1-U6gRNA2-TnT-Cre* vector as previously described (*42*). *AAV-U6gRNA1-U6gRNA2-TnT-Cre* was a gift from William Pu (Addgene plasmid #87682, RRID:Addgene_87682). Briefly, guides were chosen for our target genes of interest using CHOPCHOP v3 (*90*) (**Table S3**), choosing 4 guides split across two vectors based on minimal off-targets, predicted secondary structures, targeting of all gene isoforms, and location in relation to in-frame ATG sites. Guide sequences were swapped into the target vector between the U6 promoter and scaffold sequences.

*AAV Production and Purification:* AAV9 was produced in HEK293T cells (ATCC, CRL-3216) using a triple transfection method previously established (*44*). The HEK293T cells are routinely kept at low passage and checked for Myocoplasma through PCR (ABM, G238). Briefly, cells were seeded in 15 cm cell culture dishes and transfected at 80-90% confluency using polyethylenimine (PEI, Kyfora Bio, 24765-1) at a 1:1 PEI:DNA mass ratio. Each plate was transfected with 140 µg of rep-cap plasmid, 320 µg of the adenoviral helper plasmid (pHGTI-adeno), and 140 µg of the AAV plasmid in Opti-MEM (Thermo Scientific, 11058021). Cells were harvested and lysed 72 hours later in lysis buffer (150 mM NaCl, 20 mM Tris-HCl (pH 8.0), 1 mM $MgCl_2$). Lysates were freeze-thawed and treated with Benzonase, (EMD Millipore, 70746-3) to degrade unpackaged DNA. Viral particles were then purified using an iodixanol density gradient ultracentrifugation in a Beckman VTi50 (45k RPM, 100 min, 16°C). The fraction containing AAV was then isolated and buffer-exchanged into 1xPBS with 0.001% Pluronic F-68 (MP Biomedicals, 092750049) using Amicon Ultra-15 centrifugal filters (EMD Millipore, UFC910024).

*Titer Quantification and Validation:* Viral genome titer was measured using qPCR. Viral samples were digested with DNase 1 (Invitrogen, AM2222) to degrade plasmid DNA, and then viral genomes were released with Proteinase K incubation (NEB, P8107S). The resulting lysate was used as template for qPCR using primers targeting the *cardiac troponin T* (*cTNT*) promoter region of the plasmid (primers in **Table S1**). A standard curve was generated from 10-fold serial dilutions of the linearized AAV plasmid with known concentration. The viral titer was calculated based on Ct values and reported as vector genomes (vg) per ml. To validate AAV efficacy, neonatal mice were injected with 2E11 genome copies in less than 50 µl injection volume at P3 subcutaneously. For overexpression AAVs, hearts were collected 4 days later (wildtype mice). For knockdown AAVs, hearts were collected one week later ($Rosa26^{LSL\text{-}Cas9\text{-}P2A\text{-}GFP}$ mice). Both western blots and qPCR were performed to measure overexpression or knockdown of gene targets, as applicable.

#### Immunohistochemistry

*Section preparation and immunofluorescence protocol:* Mouse hearts were fixed in 4% PFA, soaked in 30% sucrose (VWR, VWRV0335) overnight and embedded in O.C.T. Compound (Scigen, 4586). Cryoblocks were stored at -80°C until sectioning at 10 um thickness on a Leica CM3050S Cryostat using Superfrost Plus Adhesion microscope slides (Fisher Scientific, 12-550-15). For immunofluorescent staining, cryosections were air-dried for 10 minutes and washed with 1xPBS, refixed with 4% PFA, washed with 1xPBS, permeabilized with 1xPBSTx (TritonX-100, 0.3%, Sigma Aldrich, T8787), and washed once more in 1xPBS. Slides were then incubated in blocking solution (10% Normal Donkey Serum (NDS, Jackson ImmunoResearch, 017-000-121), 1% BSA in 1xPBSTx) for 1 hour at room temperature and incubated in blocking solution with primary antibody at 4°C overnight. The next day, sections were washed with 1xPBS and incubated with corresponding secondary antibodies in blocking solution for 2 hours at room temperature. After secondary incubation, sections were washed with 1xPBS and incubated in 1:2000 Hoechst 33342 before going through final 1xPBS washes and mounted with VectaShield Antifade mounting medium. Slides were allowed to dry, and images were obtained using a Molecular Devices ImageXpress Pico Automated Cell Imaging System and Olympus FV3000 RS confocal microscope. Primary/conjugated antibodies used were Rabbit anti-cTNNI (Abcam, AB470003), Rat anti-PH3 (S28) (Abcam, AB10543), and Wheat Germ Agglutinin (555, Invitrogen, W32464 / Fluorescein, Vector Labs, FL-1021). Secondary antibodies used with Donkey anti-Rabbit 647 (Invitrogen, A31573), Goat anti-Rabbit 488 (Invitrogen, A11008), Donkey anti-Rat 647 (Invitrogen, A78947), and Goat anti-Rat 555 (Biotium, 20233). Antibody information can be found in **Table S2**. Primary antibodies were tested alone, with secondary antibody, and secondary antibody alone. PH3 quantification was performed using the Molecular Devices ImageXpress Pico Automated Cell Imaging System. The TdTomato quantification was performed using ImageJ (*91*) on selection ROIs using the AnalyzeParticles function on images that had undergone cell segmentation through CellProfiler v4.2.8 (*92*). Briefly, a pipeline was created starting from IdentifyPrimaryObjects with typical diameter between 3-100 pixels and Global threshold strategy, Minimum Cross-Entropy Thresholding method, 1.3488 Threshold smoothing scale, 1.0 Threshold correction factor, and 0.2-1.0 threshold bounds. Objects were then shrunk with ExpandOrShrinkObjects, and were edited manually to validate real cell signal. This was then converted into a binary tiff that was fed into ImageJ.

*TUNEL Assay:* The infarct zone 24 hours post LAD ligation was visualized using the Click-IT Plus TUNEL 594 Assay Kit (Thermo Scientific, C10618) according to manufacturer instructions with limited adjustments: step 2.4 (incubation) was performed at 37°C, step 2.6 (postfixation) was performed at room temperature, and 0.1% Triton-X was added to the 1xPBS in step 2.7.

*EdU Assay:* A 10 mM stock of 5-ethynyl-2-deoxyuridine (EdU) (Lumiprobe, 10540) was prepared in 1xPBS. Neonatal P2 pups were given myocardial infarction surgery as described above (Neonatal Myocardial Infarction Surgery). One day later at P3, pups were injected with OH-Tam as described above (Animals). At P7, pups were then injected with 10 mg/kg EdU and their hearts collected the next day at P8 for transverse cryosectioning. Sections were then treated to the same protocol for EdU in isolated cells as above (Neonatal cardiomyocyte isolation, culture and assays) and imaged on the Molecular Devices ImageXpress Pico Automated Cell Imaging System and Olympus FV3000 RS confocal microscope. Analysis was performed on the Molecular Devices ImageXpress Pico Automated Cell Imaging System.

#### Quantification of Fibrosis and Infarct Zone

Quantification of scar size was performed on transverse cryosections stained with Wheat Germ Agglutinin (Invitrogen, W32464, 1:100) and Rabbit anti-cTNNI (Abcam, AB47003, 1:250) with Donkey anti-Rabbit 647 (Invitrogen, A31573, 1:500). Quantification of the infarct zone was performed on transverse cryosections stained with Rabbit anti-cTNNI, Goat anti-Rabbit 488 (Invitrogen, A11008) and a 594 TUNEL assay (see above). The freehand selection tool in ImageJ (*91*) was used to trace the boundary of WGA staining in the myocardium that lacked cTNNI staining (or TUNEL positive cells), and the area was normalized to the size of the total heart section. For each heart, three sections were analyzed and averaged starting from 200 µm below the suture.

#### Quantitative Real-Time qPCR Analysis

Total RNA was isolated from heart tissue or cells using Trizol (Thermo Scientific, 15596026) and the Direct-zol RNA Miniprep Kit (Zymo Research, R2052). cDNA was created using the HiFiScript All-in-one RT Mastermix (CoWin Biosciences, CW3371M). qPCRs were performed in triplicate using FastSYBR Mixture (CoWin Biosciences, CW2621) on a QuanStudio 3 0.2 ml qPCR system (Thermo Fisher) and normalized to GAPDH mRNA expression. Oligonucleotide sequences of qPCR primers can be found in **Table S1**.

#### Protein Isolation and Western Blotting

Total protein was isolated from heart tissue or cells in RIPA buffer (with protease inhibitor (Thermo Fisher, 78438)) through homogenization in a BeadBug 6 Homogenizer (Benchmark, D1036). Cell debris were then centrifuged at 16,000xg for 15 minutes, and protein concentration was measured using the BCA protein assay (Thermo Fisher, 23225). 10-20 µg of protein was used for SDS-PAGE gel electrophoresis and transferred to a membrane using Any-KD pre-cast gels (BioRad, 4569036), Tris/Tricine/SDS running buffer (BioRad, 1610744), and Tris/Glycine transfer buffer (BioRad, 1610734). Membranes were then blocked in 5% nonfat milk for 1 hour followed by overnight incubation of primary antibodies rocking at 4°C. The next day, membranes were washed with 1xTBS buffer with 0.1% Tween (Sigma Aldrich, P9416) and incubated with a corresponding secondary antibody conjugated to horseradish peroxidase (HRP) for 2 hours rocking at room temperature. Chemiluminescent signal was then developed using SuperSignal West Pico PLUS Chemiluminescent Substrate (Thermo Fisher, 34577).

Antibodies and dilutions are the following: Rabbit anti-CFL1 (ABClonal, A1704, 1:1000), Rabbit anti-PDHA1 (AbClonal, A13687, 1:1000), Rabbit anti-TCAP (ABClonal, A22731, 1:5000), Rabbit anti-Tubulin (ABClonal, A6830, 1:3000), Goat anti-GFP (Rockland, 600-101-215, 1:500), Goat anti-Rabbit HRP (ABClonal, AB6721, 1:2000), Donkey anti-Goat HRP (Cytek Biosciences, 72-8080-M001, 1:2000), Rabbit anti-GAPDH HRP (Cell Signaling, 3682, 1:5000). All antibodies used for western blots have been validated by the manufacturer.

#### Mouse Cardiomyocyte Nuclei isolation and Fluorescence-Activated Cell Sorting

Isolation of cardiomyocyte nuclei was performed as previously described (*93*). Hearts were flash frozen and minced with a razor blade before being resuspended and grinded with a douncer in Lysis Buffer (10 mM Tris-HCl (pH 7), 10 mM NaCl, 3 mM $MgCl_2$, 0.1% NP40 (United State Biological, N3500), 1 mM DTT (Sigma Alrich, 646563) with either 1x Protease Inhibitor (Thermo Scientific, 78438) or 200U/mL RNAse inhibitor (Takara Bio, 2313B) depending on downstream workflow. Lysate was then filtered through 70 and 40 um cell strainers (Falcon, 352350 and 352340) before being centrifuged at 1000xg for 5 minutes at 4°C. The nuclei pellet was then resuspended in Wash Buffer (10% BSA, Protease/RNAse inhibitor in 1xPBS) and counted using a Countess II Automated Cell Counter (Thermo Fisher). Nuclei were split into equal amounts and stained with primary antibodies in Wash Buffer for 30 min rotating at 4°C. Nuclei were then re-centrifuged and incubated with secondary antibodies in Wash Buffer for 30 min rotating at 4°C. Hoechst 33342 (BD Pharmingen, 561908, 1:4000) was added for 5 minutes, and nuclei were re-centrifuged and washed with Wash Buffer a total of 3 times before being resuspended in Wash Buffer for FACS. Antibodies used: Rabbit anti-PCM1 (Atlas Antibodies, HPA023374, 1:250), Goat anti-TdTomato (MyBioSource, MBS448092, 1:500), Donkey anti-Rabbit 647 (Invitrogen, A31573, 1:500), Donkey anti-Goat (Invitrogen, A21432, 1:500).

Nuclei were analyzed using a BD Biosciences LSRFortessa with BD Diva 6.3 software. Single color-stained nuclei and secondary-alone-stained nuclei were used as gating controls. For analysis, at least 3 biological replicates were performed per condition. Nuclei were sorted using a BD Biosciences FACSAria Cell Sorter with BD FACSDiva 9.7 software. After sorting, nuclei were pelleted at 1500xg for 15 min at 4°C and resuspended in 5% BSA and counted.

#### Human induced pluripotent stem cell (hiPSC) culture, cardiomyocyte differentiation and assay

The WTC-Cas9 (control) cell line was derived from a wild-type human male hiPSC line WTC-11 (Coriell Institute, GM25256) by inserting CAG-rtTA::TetO-Cas9 (Addgene #73500) into the AAVS1 locus. Genome integrity was tested by digital karyotyping (Nanostring Technologies) as described previously (*49*). Cell cultures were routinely checked for mycoplasma using the LookOut Mycoplasma PCR Detection Kit (Sigma Aldrich, MP0035). The WTCCas9 cells were differentiated to hiPSC-CM and cultured using the spinner flask-based suspension system (Pfeiffer CELLspin Spinner System, Cole Palmer; CELLSPIN CONTROL UNIT #501960613; CELLSPIN STIR PLATFORM 4 POS #501960614) as previously described (*49*). Briefly, hiPSCs were grown in T80 cell culture flasks pretreated with Geltrex (Life Technologies, A143302, 1:100) and incubated at 37°C with 5% CO2 at a density of 15,000 cells/$cm^2$. hiPSCs received E8 medium daily (Life Technologies, A1517001) until 90% cell confluency was achieved. To dissociate hiPSCs, T80 flasks were washed once with 1xPBS, incubated in the incubator with Versene (Life Technologies, 1540066), and given E8 medium supplemented with 10 μM of ROCK inhibitor Y-27632 (R&D, 1254).

For differentiation, 50 million hiPSCs were added to a spinner flask with basic E8 medium and 10 μM of ROCK inhibitor for 24 h (Day-1). Cardiac differentiation was induced by changing to complete RPMI 1640 medium supplemented with B27 (w/o Insulin; basic medium, Thermo Scientific, A1895601) and 7 μM CHIR99021 (STEMCELL Technologies, 72054) (day 0). After 24 h (Day 1), the complete medium was changed to basic medium. On Day 2, the complete medium was changed again to basic medium with 5 μM IWR-1-endo (STEMCELL Technologies, 72564). On Day 4, the complete medium was changed back to basic medium. From day 7 on cells were cultured in basic medium supplemented with 1:1000 insulin (Sigma

Aldrich, I9278). Finally, cells were enzymatically dissociated on day 15 and frozen using a controlled rate freezer.

For Bulk RNAseq experiments, cryovials containing spinner-derived hPSC-CMs were thawed as described previously and plated into either 96- or 12-well plates pretreated with 1:100 diluted Geltrex at 40,000 or 800,000 cells per well, respectively. hiPSC-CMs were transfected with adenoviruses expressing *β-galactosidase (LACZ,* Control*),* human *CREB3, E2F6, ETS2, FLI1, HIF1α, MYC, NFE2L1, NFYα, NR4A1, NRF1, REST, SREBF1, THAP11, USF2, XBP1, YAP*, and *YY1* two days after plating. Adenoviral infection efficiency was assessed 24 h after the infection and over 70% of cells were infected as indicated by a red fluorescent reporter. Cell health was assessed by beating and general morphology. 48 h after the infection, hiPSC-CMs were collected for RNA or frozen for cell lysate extraction at -80°C.

#### Bulk RNAseq and data analysis

For single transcription factor RNAseq, MERCURIUS Digital RNA pertUrbation of Genes (DRUG-seq (*94, 95*)) library preparation, quality control, sequencing and alignment was performed by Alithea Genomics (Frederick, Maryland, USA). Briefly, frozen cell lysates were provided in a 96-well format (3 replicates per condition), and Illumina-compatible 3’ mRNA libraries were created through direct reverse transcription using RNA-extraction-free processing. Each RNA molecule is marked with a unique molecular identifier (UMI) and library amplification is performed with dual indexing. Libraries were sequenced on an AVITI24 instrument, with 28nt/90nt Read1/Read2 layout. Base calling and FASTQ file generation was done using bases2fastq, and the reads were aligned to the GRCh38 (human) reference genome using STARsolo v2.7.9a (*96*). For quality control, FastQC v0.11.9 was used for raw reads, RSeQC v4.0.0 (*97*) on the alignments and BBMap v38.22 (BBSplit) to estimate rRNA content.

For combinations of transcription factors RNAseq, RNA was extracted from hiPSC using Trizol and the Direct-zol RNA Miniprep Kit (Zymo Research, R2052) with 3 replicates per condition per manufacturer’s instructions. RNA quality was assessed using an Agilent 2100 TapeStation. Purified RNA was then sent to Admera Health (South Plainfield, New Jersey, USA) for mRNA-seq library preparation and sequencing. Libraries were sequenced on the Illumina NovaSeq X Plus 2x150 for 10 million read pairs. Fastq files were processed using HISAT2 v2.2.1 (*98*) using the GRCH38 Homo_sapiens genome files, Samtools v1.21 (*99*), and featureCounts from Subread v 2.0.8 (*100, 101*).

Gene counts and metadata were read into RStudio v2024.09.0+375 with R v4.41 (*102*) and analyzed with DESeq2 v1.440 (*103*) with each condition versus LACZ control. Significantly differentially expressed genes were defined with a log2FC cutoff of > |0.25| and adj_p_val < 0.05. Gene set enrichment analysis was performed using Enrichr (*104*) and the mSigDB Hallmarks 2020 database (*105*). Heatmaps and graphs were generated with pheatmap v1.0.13 and ggplot2 v4.0.3 (*106*). Gene set enrichment plots were created using msigdbr v26.1.1 for the Hallmark Homo sapiens collection and clusterProfiler v4.12.6 (*107*) with function “enricher” and pAdjustMethod of Benjamini-Hochberg. Pathway induction z-scores were calculated using known gene sets intersected with the conserved CM4 genelist (**Supp Data S13**). For each pathway, fold changes of the normalized counts with a pseudocount of +1 were calculated compared to the average LACZ and summed before applying a z-score. The CM4 cell-state matching was calculated by multiplying the log2FC of each conserved CM4 gene from the neonatal mouse CM4 dataset to the log2FC in each conditions dataset and finding the sum. Enrichment score plots were generated using plotEnrichment from fgsea v1.30.0 (*108*) using

CM4 vs CM1 DEGs (p_val_adj< 0.05, |avg_log2FC| > 0.25). Combinations of conditions were scored using combinat v 0.0.9 allowing for 3 conditions max per combination where individual log2FC were summed before multiplying to the CM4 dataset with the model focusing on additive versus average effect.

#### Neonatal Human Multiome Preparation and Analysis

*Human tissue sample preparation, sequencing and peak calling:* A control left ventricular tissue sample was collected from the heart of a female patient who died from causes unrelated to heart disease and stored at -80°C. Nuclei were isolated with the Chromium Nuclei Isolation Kit according to manufacturer instructions (10xGenomics, CG000505). Briefly, tissue samples tissue was dissociated using a plastic pestle in pre-chilled Sample Dissociation tubes and transferred to a Nuclei Isolation Column. The columns were centrifuged at 16000 rcf for 20 seconds at 4°C and processed with Debris Removal Buffer and Wash Buffer. The final nuclei pellet was resuspended in Resuspension Buffer and checked for quality control. Nuclei suspensions were then incubated with transposase and loaded onto the Chromium Next GEM Chip J (10xGenomics, PN-1000324) with partitioning oil and barcoded gel beads using the Chromium Next GEM Single Cell Multiome ATAC + Gene Expression Kit (10xGenomics, 1000285). The ATAC and RNA libraries were prepared separately according to the manufacturer protocol (CG000338). Following quality control using the Agilent TapeStation High Sensitivity D5000 ScreenTape, libraries were sequenced on an Illumina NovaSeq 6000 sequencer. snRNAseq and snATAC-seq reads were then aligned to the GRCh38 genome using the CellRanger arc v2.0.1 pipeline (*109*). Peaks were called using MACS2 v2.2.4 (*110*) with default parameters. Results were then aggregated with previously published samples to a total of 4 patients using CellRanger Arc.

*Object Creation:* The AH116860 annotation resource was loaded in RStudio with AnnotationHub v3.12.0 and the aggregated hdf5 file from CellRanger Arc v2.0.2 (containing the 3 published samples (*25*) and 1 sample above) was loaded using Seurat v5.5.0 (*111*). The RNA counts were used to build a Seurat object. The ATAC counts were annotated using Signac v1.17.1 (*112*), only using peaks in standard chromosomes from GenomeInfoDb v1.40.1. A chromatin assay was created using the ATAC counts, annotations and fragments file created with Signac and added to the Seurat object. Doublet prediction was performed using Scrublet v0.2.3 (*113*) in Python v3.11.11 (*114*). Cutoff scores were determined by the bimodal distribution in the observed transcriptome graph created by Scrublet (> 0.26). Quality control was applied to the object by subsetting for nCount_ATAC (>100, < 20,000), nCount_RNA (>300, <15,000), nFeature_RNA (>300, < 5,000, percent mitochondrial content (< 5%), nucleosome signal (<5), and TSS enrichment (>1). Pre-processing and dimensional reduction was then performed on both assays separately, starting with RunTFIDF, FindTopFeatures (min.cutoff = ‘q0’), RunSVD, and RunUMAP (reduction = ‘lsi’, dims = 2:40) for the ATAC assay with default parameters. For the RNA assay, NormalizeData (method=“LogNormalize”, scale.factor = 1e4), FindVariableFeatures (selection.method = ‘vst’, features=2500), ScaleData (regressing mitochondrial features) and RunPCA was done with default parameters. The number of dimensions was determined using ElbowPlot. Samples were then split by origin and harmonized with Harmony v1.2.4 (*115*). RunUMAP (dims=1:50, reduction=“harmony”), FindNeighbors, and FindClusters (resolution = 0.1) were then performed, and the cardiomyocyte cluster determined based on marker gene expression (*TNNI3, TNNC1, TTN, MYL4, ACTC1, MYL7, TNNT2, NKX2-5*). The FindClusters resolution was determined by at least 20 DEGs between each cluster, and well-defined separation with UMAP (Uniform Manifold Approximation and Projection) clustering. The cardiomyocyte cluster was then subset and re-scaled, harmonized, and clustered (resolution = 0.3) for both the RNA and ATAC assays. The weighted nearest neighbor map was performed to create a joint UMAP visualization from both assays with FindMultiModalNeighbors, RunUMAP, and FindClusters (resolution 0.3) with default parameters.

*snRNAseq Analysis:* Orthogene v1.10.0 (*116*) was used to convert between species orthologs with method = ‘gprofiler’. AddModuleScore was used to score the expression of CM4 and non-CM4 DEGs and visualized with ggplot2 v4.0.3 (*106*). hCM4 markers were found using FindMarkers between hCM4 and non-hCM4, subsetting for p_val_adj < 0.05 and avg_log2FC > 0.25. Gene set enrichment analysis was performed using Enrichr (*104*) and the mSigDB Hallmarks 2020 database (*105*). Correlations between ModuleScores were calculated using stats v4.4.1. For pseudotime analysis, slingshot v2.12.0 (*117*) was run with default parameters and UMAP was colored using viridis v0.6.5. To integrate the hCM dataset (RNA assay) with the previously made CM object (from GSE130699 (*18*)), FindIntegrationAnchors (dims=1:20) and IntegrateData (dims=1:20) were used. The combined object was then re-scaled, RunPCA, RunUMAP, FindNeighbors, and FindClusters (resolution = 0.1). To calculate the centroids between each cluster, the aggregate function from S4Vectors v0.42.1 was used (FUN=mean) and the euclidean distance calculated with stats v4.4.1.

*snATACseq Analysis:* To examine chromatin accessibility across an example conserved DEG (NTN1), the object was down sampled to have equal numbers of nuclei for hCM4 and non-hCM4 (576) and CoveragePlot was run to plot the region near the NTN1 TSS (chr17-9020000-9030000) extending up and downstream 500 bp. To test the differential accessibility of the NTN1 TSS peak, FindMarkers was run with test.use=“LR” and latent.vars=“nCount_ATAC”. To look at fragments per million across DEG peak regions (see below for how these were found), RegionMatrix was run with default parameters and fragment counts were summed across hCM4 and non-hCM4 populations to normalize the positionalEnrichment results. Average normalized accessibility and standard error (SEM) was calculated across genomics regions at each individual position across peaks in order to compare peak heterogeneity, and smoothed with the loess function from stats v4.4.1 with span=0.2.

*Identification of CM4 Transcription Factors:* To find peaks within 10kb of conserved DEG TSS regions, the EnsDb.Hsapiens.v86 was used to identify gene_ID, gene_name and location for each conserved DEG. To find unique TSS regions, the starting location of each gene was determined, and a GRanges object of the TSS windows was created (± 10kb) with GenomicRanges v1.56.2 (*118*) and IRanges v2.38.1. Peaks overlapping these regions were found using findOverlaps and extracted, and their sequences determined with getSeq from Biostrings v2.72.1 and BSgenome.Hsapiens.UCSC.hg38 v1.4.5. Motifs were added to the object using TFBSTools v1.42.0 (*119*) and the JASPAR2020 “Homo sapiens” matrix set (*120*). RegionStats was performed, and background peaks were determined by removing the query peaks (1,228) from all others (47,102). FindMotifs was run, and results were subset for p.adjust < 0.05. Transcription factors were then checked for cardiomyocyte expression using previously published cardiac cell type psuedobulk RNAseq (*18*) (average expression across all cardiomyocyte groups > 0.05). To identify transcription factors with binding motifs significantly enriched in peak sequences versus scrambled controls, a DNAStringSet was created using Biostrings v2.72.1 and used for Simple Enrichment Analysis (SEA) from MEMESuite v5.5.9 (RRID:SCR_001783) using the JASPAR2020_CORE_vertebrates_non-redundant dataset (*120*) and an E-value cutoff of < 10. To pair transcription factors to downstream DEGs, motif enrichment was performed on peak sequences using FIMO (Find Individual Motif Occurrences) from MEMESuite v5.5.9 (*121*) (using a .MEME file of our selected factors) with a p_value cutoff of < 0.00001. Transcription factors were then mapped back to the DEGs by identifying which peak sequences were associated with which DEG.

#### Mouse snRNAseq Sample preparation, sequencing and analysis

*TdTom snRNAseq sample preparation and sequencing:* A pool of 13 $Acta2^{CreERT2}$;*Ai75* hearts (pups injected with OH-Tam at P2, collected at P4) were pooled and processed for sorting as described above (Cardiomyocyte Nuclei isolation and Fluorescence-Activated Cell Sorting). TdTomato positive and TdTomato negative sorted CM nuclei were resuspended in 1xPBS with 5% BSA at a final concentration of ~ 1000 and 1500 nuclei/uL per sample (TdTom+ and TdTom-, respectively). Nuclei, reagents (10x Genomics, PN-1000779), GEM-X OCM 3’ Gel Beads v4 (10x Genomics, 2001126) and Partitioning Oil B (10xGenomics, 2001213) were loaded into the Chromium GEM-X 3’ OCM Chip (10xGenomics, 2001099) following manufacturer instructions. Approximately 8,300 nuclei were loaded per lane to capture ~5,000 nuclei per sample. The Chip was loaded into the Chromium Controller (10xGenomics, GEM-X 3P OCM program) to generate pooled Gel Bead-In-Emulsions (GEMs) with unique barcodes for each sample. Following reverse transcription using the GEM-RT incubation protocol, GEMs were dissolved using Recovery Agent (10xGenomics, 220016) and cDNA was purified with DynaBeads MyOne Silane beads (10xGenomics, 2000048). cDNA was then amplified with PCR for 12 cycles, and purified against with SPRIselect reagent (Beckman Coulter, B23318). To assess the DNA quality, Tapestation (Agilent) with D5000 high sensitivity screentape (Agilent, 5067-5592) was performed, and concentration measured using a Qubit DNA high sensitivity assay (Invitrogen, Q32854). The cDNA was then fragmented, end-repaired, A-tailed, size selected, and ligated with an adaptor before being purified with SPRIselect reagents according to the manufacturer instructions (10xGenomics, CG000768). Libraries were then amplified by PCR with sample indexes from the Dual Index Kit TT Set A (10xGenomics, PN-1000215) for 13 cycles, as estimated from the cDNA concentration. Final PCR products were then put through double-sider size selection with SPRIselect reagents, and library quality was assessed using TapeStation (Agilent) with D1000 screentapes (Agilent, 5067-5582) and Qubit DNA high sensitivity assay. The library sequencing was performed by Admera Health (South Plainfield, New Jersey, USA) using the Illumina NovaSeq X Plus system with 150 × 2 chemistry on a 10B flow cell. The resulting FASTQ files were processed and demultiplexed with CellRanger v10.0.0 multi using the refdata-gex-GRCm39-2024-A reference dataset.

*TdTom snRNAseq analysis*: CellRanger outs were read into R through Seurat with Read10X individually for each sample. Individual Seurat objects were created and scrublet applied for double prediction (>0.2). Seurat objects were then merged and subset for nCount_RNA (>300, < 15000), nFeature_RNA (>300, <5000), and percent.mito (<20%) before being run with NormalizeData (normalization.method = “LogNormalize”’, scale.factor = 1e4), FindVariableFeatures (selection,method = ‘vst’, features = 2500), ScaleData, RunPCA, RunHarmony, RunUMAP (dims = 1:50), FindNeighbors, FindClusters (resolution = 0.2) and plotted using UMAPPlot. The number of dimensions was determined using ElbowPlot. The FindClusters resolution was determined by at least 20 DEGs between each cluster, and well-defined separation with UMAP (Uniform Manifold Approximation and Projection) clustering. Small outliers of non-CM clusters were then cleaned up by examining CM markers (*Tnnt2,*

*Tnni3, Myh6, Myh7, Actc1, Myl2, Tnni1, Ttn*). After this subsetting, the cleaned object received the same steps above. Cell cycle stage was determined using CellCycleScoring through Seurat as previously described (*122*). TdTom+ vs TdTom- DEGs were found using FindMarkers, subsetting for p_val_adj < 0.05 and avg_log2FC > 1 (for positive) or < 0.1 (for negative) to achieve comparable numbers of DEGs. Gene set enrichment analysis was performed using Enrichr (*104*) and the mSigDB Hallmarks 2020 database (*105*). Correlation of TdTom DEGs with CM DEGs and general expression of TdTom DEGs in neonatal CMs was performed using AddModuleScore for each gene list in the neonatal CM object (GSE130699 (*18*)). Graphs were generated with pheatmap v1.0.13 and ggplot2 v4.0.3 (*106*). Enrichment score plots were generated using plotEnrichment from fgsea v1.30.0 (*108*) using CM4 vs CM1 DEGs (p_val_adj< 0.05, |avg_log2FC| > 1). Integration of the CM4 cluster with the TdTom object was performed by subsetting the CM4 cells from the neonatal CM object and running FindIntegrationAnchors, then running ScaleData, RunPCA, RunHarmony, RunUMAP (dims= 1:20), FindNeighbors, and FindClusters (resolution = 0.04).

*Embryonic to Neonatal Mouse analysis:* Processed data was downloaded from GSE193346 (*35*) and subset for cell_type_broad = “cardiomyocyte”. DEGs of CM4 P1 1 day post-MI were found using FindMarkers between P1_CM4_MI_D1 and P1_nonCM4_MI_D1 with p_val_adj < 0.05 on the CM dataset from GSE130699 (*18*). Visualization of the gene set z-scores over time was performed with pheatmap v1.0.13 and DotPlot from Seurat v 5.5.0 (*111*). Hierarchical clustering was performed using dist, hclust and cutree from stats v4.4.1 with method = “ward.D2”. Gene ontology terms were identified using Metascape v3.5.20260701 (*123*).

#### Adult Zebrafish 7dpi snRNAseq sample preparation and sequencing

Seven days post-amputation injury (dpi), whole hearts were harvested using a standard protocol (*124*) and placed in Heparin Buffer (10 UI/ml Heparin, 1X Pen/Strep, in 1X PBS) on ice. Non-ventricular tissue was dissected away, ventricular chambers were opened to release blood, and three ventricles were pooled for each of two replicates in microfuge tubes. After treatment with 1X RBC lysis buffer (BioRad), nuclei were isolated and permeabilized according to 10x Genomics Protocol “Nuclei Isolation from Complex Tissues for Single Cell Multiome ATAC + Gene Expression Sequencing” (CG000375), with minor modifications. Ventricles were homogenized 20X with a Pellet Pestle. After lysis, the mix was pipetted 3X with a wide-bore pipette tip and passed through a 40 µm Foxx EZFlow cell strainer into a 5 ml Falcon tube (#352063). Nuclei were washed and resuspended (800 µl) in 1XPBS/2%BSA/1U/ml RNAse. 7AAD staining and FACS sorting were omitted. After washing, the nuclei were centrifuged twice, leaving ~50 µl supernatant after the first and as little as possible after the second. Nuclei were resuspended in 20 µl chilled Diluted Nuclei Buffer and passed through a 40 µm Flowmi Cell Strainer to remove debris, yielding ~10-12 µl of suspended nuclei, of which 5 µl was used to determine the nuclear concentration (~1,000/µl) and the other 5 µl was processed for multiome analysis according to the “Chromium Next GEM Single Cell Multiome ATAC + Gene Expression User Guide” (CG000338). The ATAC and Gene expression libraries were sequenced with a NovaSeq 6000 system (S4 flow cell) using the v1.5 Reagent Kit (150 PE), targeting 75G and 31.25G per replicate for the ATAC and Gene Expression libraries, respectively. snRNAseq and snATAC-seq reads were then aligned to the GRCz11 genome using the CellRanger arc pipeline (mkdir and count) (*109*). snATAC-seq data was not utilized here and will be presented in future work.

#### Cross species Sequencing Analysis

*Integration of Adult Zebrafish 7dpi and Neonatal Mus CM Datasets*: Seurat objects were created for both adult zebrafish 7dpi replicates in R using the RNA CellRanger outs. Seurat objects were merged, log normalized, FindVariableFeatures (vst, nfeatures=“2500”), and scaled before running PCA, Harmony, and UMAP (dims=1:50). Clustering was done after FindNeighbors and FindClusters (resolution = 0.5). Orthogene v1.10.0 (*116*) was used to convert between species orthologs with method = ‘gprofiler’. Myocardium was subset using established marker genes (including *cmlc1, my17, actc1, tnni4a, tnnt2a*) and the object was combined with the neonatal *Mus* CM object (GSE130699 (*18*)) using FindIntegrationAnchors, and then was processed with ScaleData, RunPCA, RunUMAP (dims=1:20), FindNeighbors, FindClusters (resolution = 0.2) and visualized with UMAPPlot. The Euclidean distances between centroids were calculated using the aggregate function from S4Vectors v0.42.1 (FUN=mean) and stats v4.4.1.

*Integration of Adult Spiny Mouse and Adult Mus CM objects:* The Adult Spiny mouse CM object was created by reading in the processed dataset (*13*) to R using Seurat. The object then had FindVariableFeatures, ScaleData, RunPCA, Harmony, RunUMAP (dims=1:50), FindNeighbors, and FindClusters (resolution=1) applied as described above. The Adult *Mus* CM object was acquired from GSE281772 (*125*). The Adult Spiny mouse CM and Adult *Mus* CM objects were then integrated using FindIntegrationAnchors and were re-ran for ScaleData, RunPCA, RunUMAP (dims=1:20), FindNeighbors, and FindClusters (resolution=0.2). Metadata slots were added to determine injured or sham condition in the Adult Spiny Mouse dataset (all shown analysis was done with sham). DEGs between the sham Adult Spiny mouse and the Adult *Mus* CM were determined using FindMarkers with a p_val_adj < 0.05 and avg_log2FC > 0.25.

*Integration of Sham Adult Spiny Mouse and Neonatal Mus CM Datasets*: The Adult Spiny mouse CM object was integrated with the neonatal *Mus* CM object (GSE130699 (*18*)) using FindIntegrationAnchors, and was subset for the sham Spiny condition before running ScaleData, RunPCA, RunUMAP (dims=1:20), FindNeighbors, FindClusters (resolution = 0.2) and visualized with UMAPPlot. The Euclidean distances between centroids were calculated using the aggregate function from S4Vectors v0.42.1 (FUN=mean) and stats v4.4.1. The neonatal *Mus* dataset was also integrated with the adult Spiny+adult *Mus* dataset above to identify the proportion of nuclei from each sample that overlapped with the neonatal CM4 cluster.

*Integration of Sham Adult Spiny Mouse, Adult Mus, Adult Zebrafish, and Neonatal Mus CM Datasets*: The Adult Spiny+Adult *Mus* dataset above was further integrated with an uninjured adult zebrafish dataset (GSE279845 (*17*)) and neonatal *Mus* P1_Sham dataset (GSE130699 (*18*)) using FindIntegrationAnchors. ScaleData, RunPCA, RunUMAP (dims=1:20), FindNeighbors, FindClusters (resolution = 0.2) and visualized with UMAPPlot. The Euclidean distances between centroids were calculated using the aggregate function from S4Vectors v0.42.1 (FUN=mean) and stats v4.4.1. Orthogene v1.10.0 (*116*) was used to convert between species orthologs with method = ‘gprofiler’.

*CM4 cell state identification:* Orthogene v1.10.0 (*116*) was used to convert between species orthologs with method = ‘gprofiler’. AddModuleScore was used to score the expression of CM4 markers (or markers in regenerative vs nonregenerative species) in each dataset and visualized with ggplot2 v4.0.3 (*106*). Markers between the adult sham Zebrafish and adult sham Medaka CMs (GSE262689 (*16*)) were determined using FindMarkers with a p_val_adj < 0.05 and avg_log2FC > 0.25. The STEREO-seq processed object (*22*) was read into R from (https://db.cngb.org/stomics/zebrafish_VRH/) and CM4 markers were converted using orthogene (method = “gprofiler”) and added to the STEREO-seq object through AddModuleScore and visualized using ggplot.

#### Statistics

All statistical analyses outside of R were performed using GraphPad Prism v10.0.1 for Windows (www.graphpad.com). Tests used were Wilcoxon rank sum tests with continuity correction to compare module scores in snRNAseq, Chi-square test to compare distributions, one-way ANOVA for multiple comparisons, one-way ANOVA with Sidak’s correction for specific multiple comparisons, one-way ANOVA with Dunnett’s multiple comparison correction for multiple comparisons against a control, unpaired, two-tailed t-test with Welch’s correction to compare two groups, paired, two-tail t-test for paired groups, logistic regression for snATAC-seq, Fisher exact test with Benjamini-Hochberg correction for GSEA and weighted Kolmogorov-Smirnov multilevel split Monte Carlo algorithm adjusted with Benjamini-Hochberg correction for GSEA Enrichment Plots from fgsea v1.30.0 (*108*) . Graphs were created using the mean and s.e.m. for error bars unless stated otherwise. P values are represented as the following: no significance, $P > 0.05$; *$P \leq 0.05$; **$P \leq 0.01$; ***$P \leq 0.001$; ****$P \leq 0.0001$. Statistical details, such as tests used and number of biological replicates (n), can be found in each figure legend. Sample size determination was not performed. Each experiment was performed at least twice, excluding snRNAseq, which was performed on biological pools as indicated above. Experiments used both male and female animals, and no significant sex-based biases were observed. Litter-based randomization was practiced with neonatal conditions, and surgeons/echocardiographs were blinded to the genotype/treatment during all procedures and analysis. Data exclusion criteria (such as a failed ligation verified by IHC or statistical outliers by ROUT tests) were predefined prior to data collection. Data points that met these criteria were removed.
