## Supplemental Figures with Captions for "An Evolutionarily Conserved Cardiomyocyte State Enables Heart Regeneration"

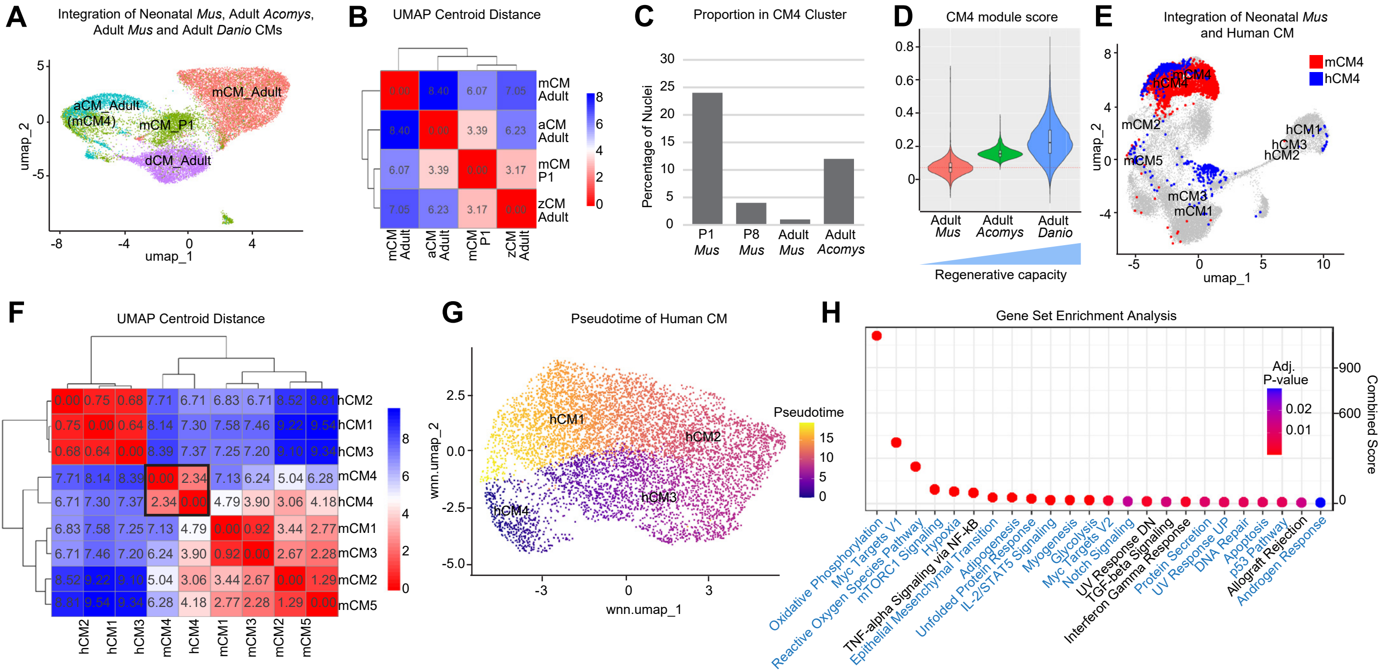

A
Integration of Neonatal Mus, Adult Acomys, Adult Mus and Adult Danio CMs
umap_2
5
0
-5
-8
-4
0
4
umap_1
mCM_Adult
aCM_Adult
(mCM4)
mCM_P1
dCM_Adult

B
UMAP Centroid Distance
0.00 8.40 6.07 7.05 mCM Adult
8.40 0.00 3.39 6.23 aCM Adult
6.07 3.39 0.00 3.17 mCM P1
7.05 6.23 3.17 0.00 zCM Adult
mCM Adult
aCM Adult
mCM P1
zCM Adult
8
6
4
2
0

C
Proportion in CM4 Cluster
Percentage of Nuclei
30
25
20
15
10
5
0
P1 Mus
P8 Mus
Adult Mus
Adult Acomys

D
CM4 module score
0.8
0.6
0.4
0.2
0
Adult Mus
Adult Acomys
Adult Danio
Regenerative capacity

E
Integration of Neonatal Mus and Human CM
mCM4
hCM4
umap_2
8
4
0
-4
-5
0
5
10
umap_1
mCM4
hCM4
mCM2
mCM5
hCM1
hCM3
hCM2
mCM3
mCM1

F
UMAP Centroid Distance
0.00 0.75 0.68 7.71 6.71 6.83 6.71 8.52 8.81 hCM2
0.75 0.00 0.64 8.14 7.30 7.58 7.46 9.22 9.54 hCM1
0.68 0.64 0.00 8.39 7.37 7.25 7.20 9.10 9.34 hCM3
7.71 8.14 8.39 0.00 2.34 7.13 6.24 5.04 6.28 mCM4
6.71 7.30 7.37 2.34 0.00 4.79 3.90 3.06 4.18 hCM4
6.83 7.58 7.25 7.13 4.79 0.00 0.92 3.44 2.77 mCM1
6.71 7.46 7.20 6.24 3.90 0.92 0.00 2.67 2.28 mCM3
8.52 9.22 9.10 5.04 3.06 3.44 2.67 0.00 1.29 mCM2
8.81 9.54 9.34 6.28 4.18 2.77 2.28 1.29 0.00 mCM5
hCM2
hCM1
hCM3
mCM4
hCM4
mCM1
mCM3
mCM2
mCM5
8
6
4
2
0

G
Pseudotime of Human CM
wnn.umap_2
2.5
0.0
-2.5
-5.0
-3
0
3
wnn.umap_1
hCM1
hCM2
hCM3
hCM4
Pseudotime
15
10
5
0

H
Gene Set Enrichment Analysis
Adj. P-value
0.02
0.01
900
600
0
Combined Score
Oxidative Phosphorylation
Myc Targets V1
Reactive Oxygen Species Pathway
mTORC1 Signaling
Hypoxia
TNF-alpha Signaling via NF-kB
Epithelial Mesenchymal Transition
Adipogenesis
Unfolded Protein Response
IL-2/STAT5 Signaling
Myogenesis
Glycolysis
Myc Targets V2
Notch Signaling
UV Response DN
TGF-beta Signaling
Interferon Gamma Response
Protein Secretion
UV Response UP
DNA Repair
Apoptosis
p53 Pathway
Allograft Rejection
Androgen Response

**Fig. S1. Identification of an evolutionarily conserved regenerative state of cardiomyocytes.** **(A)** UMAP Plot of integrated uninjured adult *Mus* (mCM) (*10*), adult *Acomys* (aCM), adult *Danio* (dCM) (*8*), and neonatal P1 *Mus* CM (*9*). Location of neonatal mCM4 cluster is given in parenthesis. **(B)** Pairwise Euclidean distances between UMAP clusters from (A). **(C)** Percentage of nuclei from *Mus* (ages P1, P8, and adult) and *Acomys* (adult) assigned as mCM4. **(D)** Violin plot of the CM4 program module score in uninjured adult *Mus, Acomys,* and *Danio* CM. **(E)** UMAP Plot of integrated neonatal human CM (hCM) (*17*) with neonatal *Mus* CM (mCM). (**F**) Pairwise Euclidean distances between UMAP clusters from (E). **(G)** Monocle pseudotime analysis on hCM clusters. **(H)** Gene Set Enrichment analysis (mSIGDB Hallmark 2020) terms from hCM4 markers versus other hCM. **Statistics:** Statistics used were Fisher exact test with Benjamini-Hochberg correction (H). **Abbreviations:** CM-Cardiomyocytes, GSEA-Gene Set Enrichment Analysis, hCM-Human cardiomyocytes, mCM-Mouse cardiomyocytes, P-Postnatal Day.

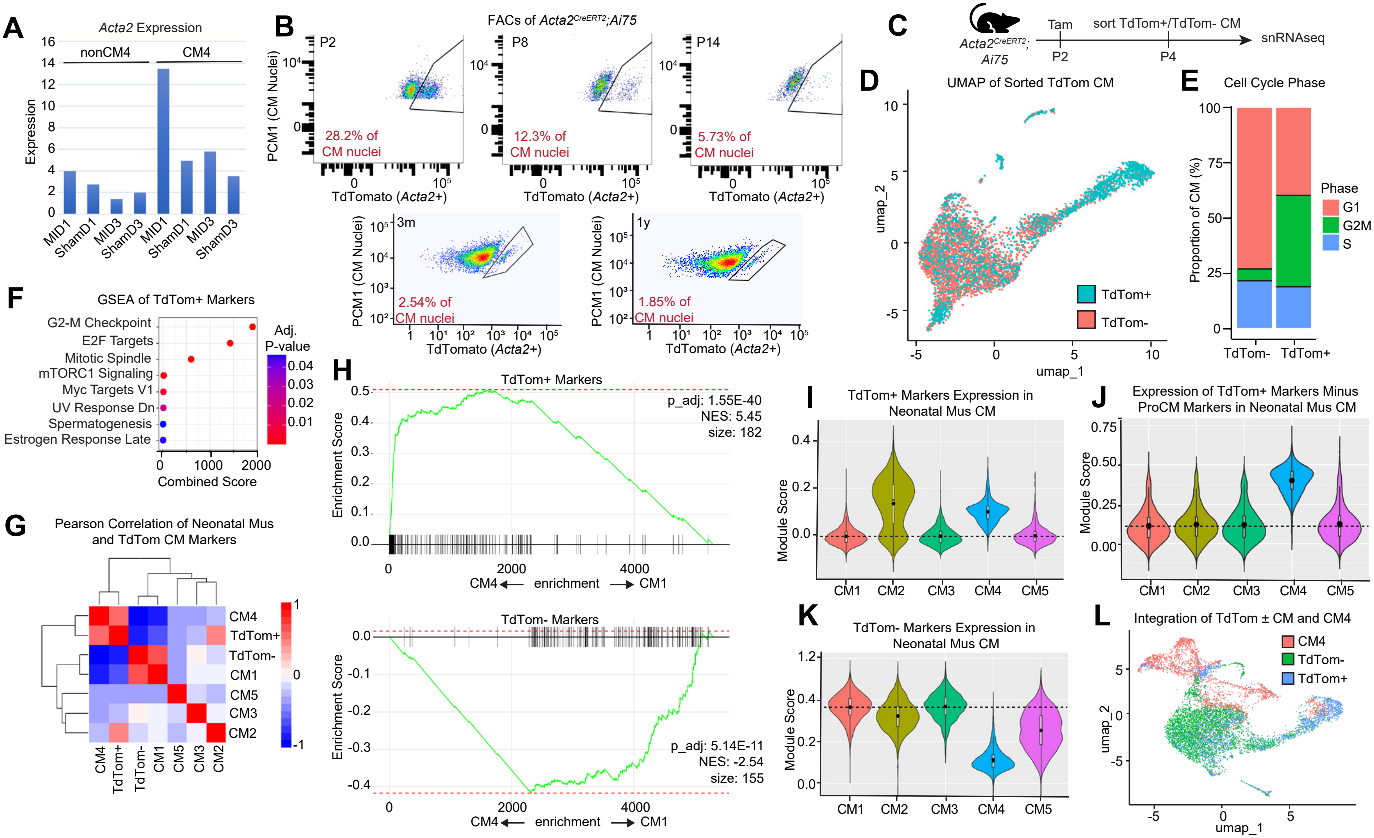

A
Acta2 Expression
nonCM4
CM4
Expression
0 2 4 6 8 10 12 14 16
MID1 ShamD1 MID3 ShamD3 MID1 ShamD1 MID3 ShamD3
B
FACs of $Acta2^{CreERT2};Ai75$
PCM1 (CM Nuclei)
P2
28.2% of CM nuclei
$10^4$ 0
0 $10^5$
TdTomato (Acta2+)
P8
12.3% of CM nuclei
$10^4$ 0
0 $10^5$
TdTomato (Acta2+)
P14
5.73% of CM nuclei
$10^4$ 0
0 $10^5$
TdTomato (Acta2+)
3m
2.54% of CM nuclei
PCM1 (CM Nuclei)
$10^5$ $10^4$ $10^3$ $10^2$
1 $10^1$ $10^2$ $10^3$ $10^4$ $10^5$
TdTomato (Acta2+)
1y
1.85% of CM nuclei
PCM1 (CM Nuclei)
$10^5$ $10^4$ $10^3$ $10^2$
1 $10^1$ $10^2$ $10^3$ $10^4$ $10^5$
TdTomato (Acta2+)
C
$Acta2^{CreERT2};$ Ai75
Tam
P2
sort TdTom+/TdTom- CM
P4
snRNAseq
D
UMAP of Sorted TdTom CM
umap_2
10 5 0 -5
-5 0 5 10
umap_1
TdTom+
TdTom-
E
Cell Cycle Phase
Proportion of CM (%)
100 75 50 25 0
TdTom- TdTom+
Phase
G1
G2M
S
F
GSEA of TdTom+ Markers
G2-M Checkpoint
E2F Targets
Mitotic Spindle
mTORC1 Signaling
Myc Targets V1
UV Response Dn
Spermatogenesis
Estrogen Response Late
0 1000 2000
Combined Score
Adj. P-value
0.04
0.03
0.02
0.01
G
Pearson Correlation of Neonatal Mus and TdTom CM Markers
CM4
TdTom+
TdTom-
CM1
CM5
CM3
CM2
CM4 TdTom+ TdTom- CM1 CM5 CM3 CM2
1
0
-1
H
TdTom+ Markers
Enrichment Score
0.5 0.4 0.3 0.2 0.1 0.0
p_adj: 1.55E-40
NES: 5.45
size: 182
0 2000 4000
CM4 ← enrichment → CM1
TdTom- Markers
Enrichment Score
0.0 -0.1 -0.2 -0.3 -0.4
p_adj: 5.14E-11
NES: -2.54
size: 155
0 2000 4000
CM4 ← enrichment → CM1
I
TdTom+ Markers Expression in Neonatal Mus CM
Module Score
0.4 0.2 0.0
CM1 CM2 CM3 CM4 CM5
J
Expression of TdTom+ Markers Minus ProCM Markers in Neonatal Mus CM
Module Score
0.75 0.50 0.25 0.00
CM1 CM2 CM3 CM4 CM5
K
TdTom- Markers Expression in Neonatal Mus CM
Module Score
1.2 0.4 0.2 0.0
CM1 CM2 CM3 CM4 CM5
L
Integration of TdTom ± CM and CM4
umap_2
5 0 -5
-5 0 5
umap_1
CM4
TdTom-
TdTom+

**Fig. S2. An Ai75 Model for *Acta2* Positive Nuclei. (A)** *Acta2* expression in different cardiomyocyte clusters/conditions using psuedobulk of a snRNAseq dataset of neonatal *Mus* CM (*9*). **(B)** Representative FACs of the $Acta2^{CreERT2};Ai75$ mouse line injected with tamoxifen at P2, P8, P14, 3m, and 1y. Only CM nuclei are shown, labeled with PCM1 (# CM nuclei: P2=3781, P8=1985, P14=1541, 3m=9401, 1y=7944). **(C)** Schema for sorting TdTom CM nuclei from the $Acta2^{CreERT2};Ai75$ mouse line. **(D)** UMAP plot of sorted TdTom CM (#nuclei: TdTom- = 3657, TdTom+ = 1838). **(E)** Proportion of sorted TdTom CM in each cell cycle phase. **(F)** Gene Set Enrichment analysis (mSIGDB Hallmark 2020) terms from TdTom+ markers versus TdTom- CMs. **(G)** Correlation matrix of module scores for markers of each neonatal *Mus* CM cluster and TdTom cluster performed in the neonatal *Mus* CM snRNAseq object. **(H)** Enrichment analysis for (top) TdTom+ and (bottom) TdTom- markers for enrichment between CM4 and CM1 markers. **(I)** Violin plot of a module score for TdTom+ markers in neonatal *Mus* CM clusters. Black dotted line denotes the baseline expression from CM1. **(J)** Violin plot of a module score for TdTom+ markers minus the ProCM program in neonatal *Mus* CM clusters. Black dotted line denotes the baseline expression from CM1. **(K)** Violin plot of a module score for TdTom- markers in neonatal *Mus* CM clusters. Black dotted line denotes the baseline expression from CM1. **(L)** UMAP plot of sorted TdTom CM integrated with CM4 (#nuclei: CM4=2393). **Statistics:** Statistics used were Fisher exact test with Benjamini-Hochberg correction (F) and weighted Kolmogorov-Smirnov multilevel split Monte Carlo algorithm adjusted with Benjamini-Hochberg method (H). **Abbreviations:** CM-Cardiomyocytes, FACs-Fluorescence-Activated Cell Sorting, GSEA-Gene Set Enrichment Analysis, NES -Normalized Enrichment Score, P-Postnatal Day, Tam-Tamoxifen, TdTom-TdTomato.

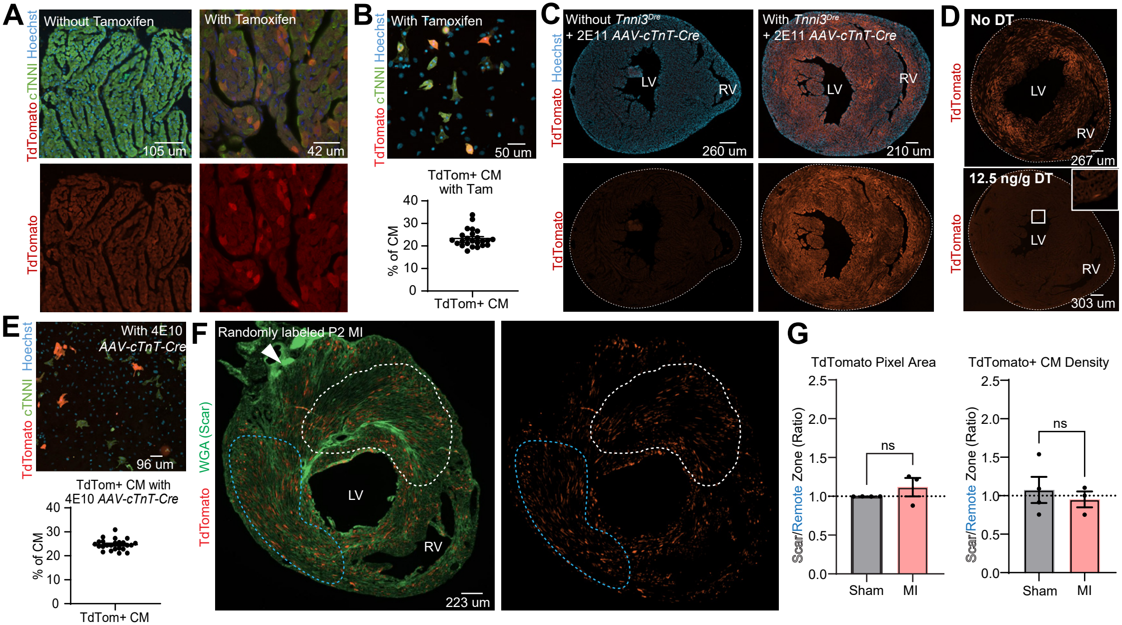

A
TdTomato cTNNI Hoechst
Without Tamoxifen
105 um
With Tamoxifen
42 um
TdTomato
B
TdTomato cTNNI Hoechst
With Tamoxifen
50 um
TdTom+ CM with Tam
% of CM
40
30
20
10
0
TdTom+ CM
C
TdTomato Hoechst
Without *Tnni3*$^{Dre}$ + 2E11 *AAV-cTnT-Cre*
LV
RV
260 um
With *Tnni3*$^{Dre}$ + 2E11 *AAV-cTnT-Cre*
LV
RV
210 um
TdTomato
D
TdTomato
No DT
LV
RV
267 um
TdTomato
12.5 ng/g DT
LV
RV
303 um
E
TdTomato cTNNI Hoechst
With 4E10 *AAV-cTnT-Cre*
96 um
TdTom+ CM with 4E10 *AAV-cTnT-Cre*
% of CM
40
30
20
10
0
TdTom+ CM
F
TdTomato WGA (Scar)
Randomly labeled P2 MI
LV
RV
223 um
G
TdTomato Pixel Area
Scar/Remote Zone (Ratio)
2.5
2.0
1.5
1.0
0.5
0.0
ns
Sham
MI
TdTomato+ CM Density
Scar/Remote Zone (Ratio)
2.5
2.0
1.5
1.0
0.5
0.0
ns
Sham
MI

**Fig. S3. A dual-recombinase Model for *Acta2*+ Cardiomyocytes. (A)** Immunofluorescent image of CM (cTNNI, green) positive for TdTom (red) in the $Acta2^{CreERT2}$*;*$Tnni3^{Dre}$*;LSL-RSR-TdT-DTR* mouse line with or without tamoxifen injection. Nuclei are in blue. **(B)** (top) Isolated primary cells from P5 mouse hearts after labeling at P3 using tamoxifen in the $Acta2^{CreERT2}$*;*$Tnni3^{Dre}$*;LSL-RSR-TdT-DTR* mouse line (see schema in Fig. 2Q). (bottom) CM (cTNNI, green) positive for TdTom (red) represent ~24% of all CM, nuclei are in blue (n=6 pooled hearts, 24 wells). **(C)** Immunofluorescent image of TdTom+ CM (red) in the $Acta2^{CreERT2}$*;*$Tnni3^{Dre}$*;LSL-RSR-TdT-DTR* mouse line injected with 2E11 *AAV-cTnT-Cre* with or without the $Tnni3^{Dre}$ allele. Nuclei are in blue. **(D)** Immunofluorescent image of TdTom+ CM (red) in the $Acta2^{CreERT2}$*;*$Tnni3^{Dre}$*;LSL-RSR-TdT-DTR* mouse line with and without injection of 12.5 ng/g DT. **(E)** (top) Isolated primary cells from P5 mouse hearts after random CM labeling at P2 using *AAV-cTNT-Cre* in the $Tnni3^{Dre}$*;LSL-RSR-TdT-DTR* mouse line (see schema in Fig 2Q). (bottom) CM (cTNNI, green) positive for TdTom (red) represent ~24% of all CM, nuclei are in blue (n=7 pooled hearts, 24 wells). **(F)** Immunofluorescent image of randomly labeled TdTom+ CM (red) and the scar (WGA, green) in hearts 3 weeks post P2 MI/Sham surgery. A white dotted line indicates the injured area, a blue dotted line indicates the remote zone, and a white arrowhead indicates the suture position. **(G)** TdTom pixel area and TdTom+ CM density in the scar area versus the remote zone in either sham or MI hearts from (F) (n: Sham=4, MI=3). **Statistics**: ns > 0.05. Statistics used were unpaired, two-tailed t-test with Welch’s correction (G). **Abbreviations**: CM-Cardiomyocytes, DT-Diphtheria Toxin, LV-Left Ventricle, MI-Myocardial Infarction, P-Postnatal Day, RV-Right Ventricle, Tam-Tamoxifen, TdTom-TdTomato.

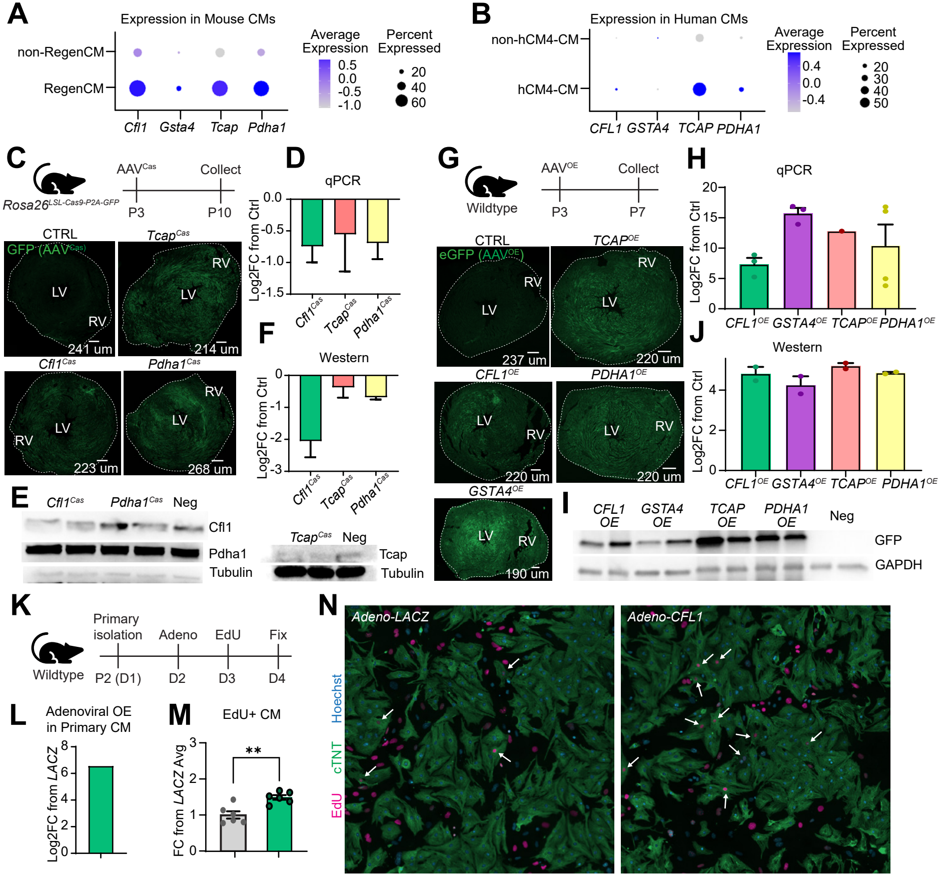

A
Expression in Mouse CMs
non-RegenCM
RegenCM
Cfl1
Gsta4
Tcap
Pdha1
Average Expression
0.5
0.0
-0.5
-1.0
Percent Expressed
20
40
60
B
Expression in Human CMs
non-hCM4-CM
hCM4-CM
CFL1
GSTA4
TCAP
PDHA1
Average Expression
0.4
0.0
-0.4
Percent Expressed
20
30
40
50
C
$Rosa26^{LSL-Cas9-P2A-GFP}$
$AAV^{Cas}$
Collect
P3
P10
CTRL
GFP ($AAV^{Cas}$)
LV
RV
241 um
$Tcap^{Cas}$
RV
LV
214 um
$Cfl1^{Cas}$
LV
RV
223 um
$Pdha1^{Cas}$
RV
LV
268 um
D
qPCR
Log2FC from Ctrl
0.0
-0.5
-1.0
-1.5
$Cfl1^{Cas}$
$Tcap^{Cas}$
$Pdha1^{Cas}$
E
$Cfl1^{Cas}$
$Pdha1^{Cas}$
Neg
Cfl1
Pdha1
Tubulin
$Tcap^{Cas}$
Neg
Tcap
Tubulin
F
Western
Log2FC from Ctrl
0
-1
-2
-3
$Cfl1^{Cas}$
$Tcap^{Cas}$
$Pdha1^{Cas}$
G
Wildtype
$AAV^{OE}$
Collect
P3
P7
CTRL
eGFP ($AAV^{OE}$)
RV
LV
237 um
$TCAP^{OE}$
RV
LV
220 um
$CFL1^{OE}$
LV
RV
220 um
$PDHA1^{OE}$
LV
RV
220 um
$GSTA4^{OE}$
LV
RV
190 um
H
qPCR
Log2FC from Ctrl
20
15
10
5
0
$CFL1^{OE}$
$GSTA4^{OE}$
$TCAP^{OE}$
$PDHA1^{OE}$
I
CFL1 OE
GSTA4 OE
TCAP OE
PDHA1 OE
Neg
GFP
GAPDH
J
Western
Log2FC from Ctrl
4
2
0
$CFL1^{OE}$
$GSTA4^{OE}$
$TCAP^{OE}$
$PDHA1^{OE}$
K
Wildtype
Primary isolation
Adeno
EdU
Fix
P2 (D1)
D2
D3
D4
L
Adenoviral OE in Primary CM
Log2FC from LACZ
8
6
4
2
0
M
EdU+ CM
FC from LACZ Avg
3
2
1
0
**
N
EdU
cTNT
Hoechst
Adeno-LACZ
Adeno-CFL1

**Fig. S4. The RegenCM program is both necessary and sufficient for neonatal regeneration**. **(A)** Expression of RegenCM markers in a snRNAseq neonatal *Mus* CM dataset (*9*). **(B)** Expression of RegenCM markers in a snRNAseq neonatal hCM dataset (*17*). **(C)** (Top) Schema for validation of CASAAV system in $Rosa26^{LSL\text{-}Cas9\text{-}P2A\text{-}GFP}$ mice. (Bottom) Immunofluorescent image of RegenCM gene $AAV^{Cas}$-mediated knockdown (GFP, green). Heart section is outlined with white dotted line. **(D)** qPCR of $AAV^{Cas}$-mediated knockdown in whole ventricular tissue using schema from (G) (n: Neg-3, $Cfl1^{Cas}$-2, $Tcap^{Cas}$-2, $Pdha1^{Cas}$-2). **(E)** Western blot of $AAV^{Cas}$-mediated knockdown in whole ventricular tissue using schema from (G) (n: Neg-1, $Cfl1^{Cas}$-2, $Tcap^{Cas}$-2, $Pdha1^{Cas}$-2). (**F**) Western blot analysis (Normalized Grey Value) from (E). **(G)** (Top) Schema for validation of $AAV^{OE}$-mediated overexpression in wildtype mice. (Bottom) Immunofluorescent image of RegenCM gene overexpression (eGFP, green). Heart section is outlined with white dotted line. **(H)** qPCR of $AAV^{OE}$-mediated overexpression in whole ventricular tissue using schema from (C) (n: Neg-1, $CFL1^{OE}$-3, $GSTA4^{OE}$-3, $TCAP^{OE}$-1, $PDHA1^{OE}$-4). **(I)** Western blot of $AAV^{OE}$-mediated overexpression of GFP in whole ventricular tissue using schema from (C) (n: Neg-2, $CFL1^{OE}$-2, $GSTA4^{OE}$-2, $TCAP^{OE}$-2, $PDHA1^{OE}$-2). **(J)** Western blot analysis (Normalized Grey Value) from (I). **(K)** Schema for primary isolations of wildtype P2 mouse CM for adenoviral overexpression, EdU incorporation, and collection. **(L)** qPCR of *Adeno-CFL1* as compared to *LACZ* control in primary CM (n=1 well of pooled hearts). **(M)** Fold change from the average *LACZ* of EdU+ CM / all CM from samples in (N) (n for both: 2 trials of 3 technical replicates of pooled hearts). **(N)** Immunofluorescent image of P2 primary CM (cTNT, green) with EdU incorporation (pink, noted with white arrows) with either *Adeno-LACZ* or *Adeno-CFL1* overexpression. Nuclei are given with hoechst (blue). **Statistics**: $**P \leq 0.01$. Statistics used were unpaired, two-tailed t-test (M). **Abbreviations**: AAV-Adeno-associated Virus, Adeno-Adenovirus, CM-Cardiomyocytes, D-Day, FC-Fold Change, hCM-Human Cardiomyocyte, KD-Knockdown, LV-Left Ventricle, MI-Myocardial Infarction, NGV-Normalized Grey Value, OE-Overexpression, P-Postnatal Day, RegenCM-Regeneration-Competent Cardiomyocyte, RV-Right Ventricle.

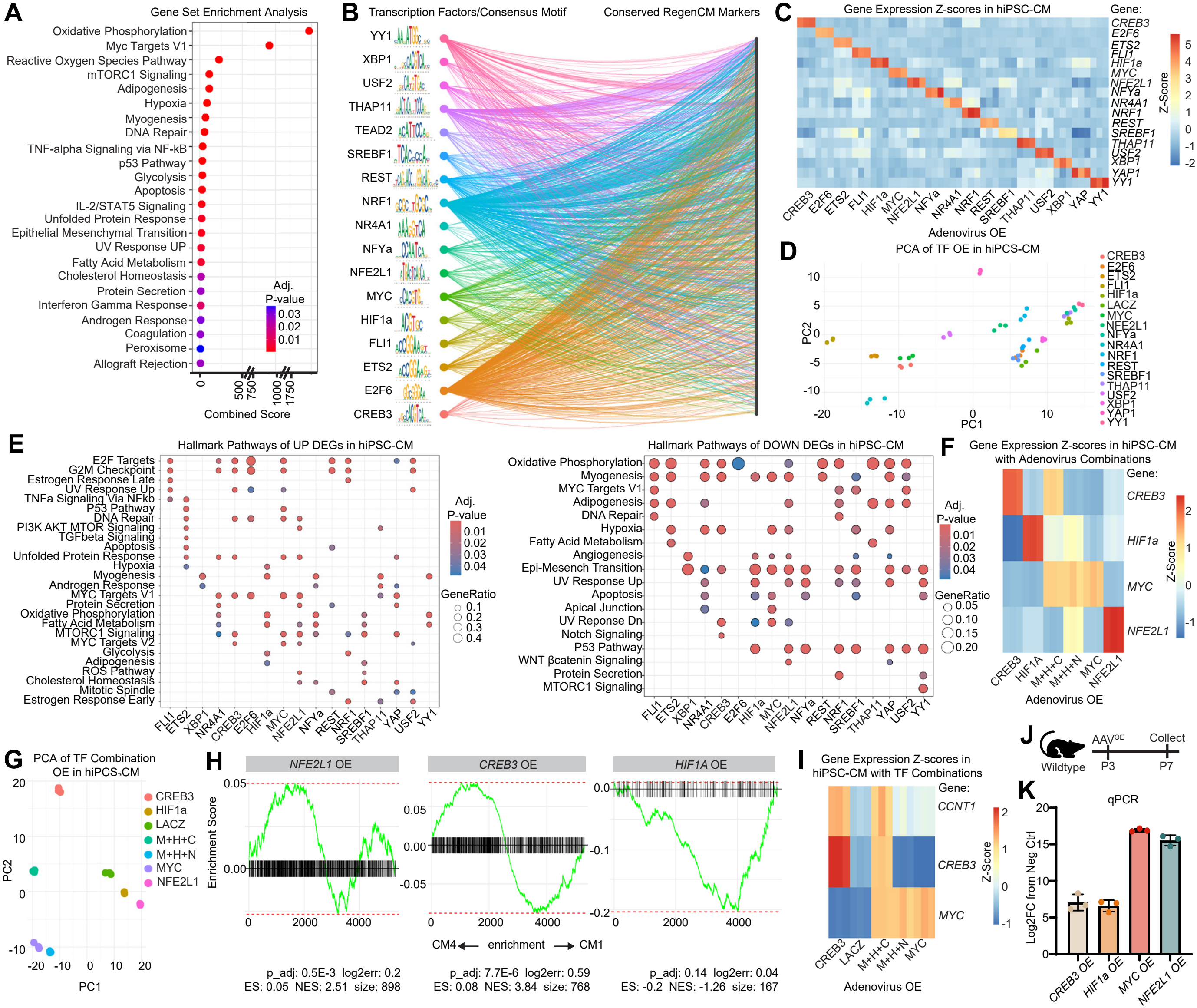


A
Gene Set Enrichment Analysis
Oxidative Phosphorylation
Myc Targets V1
Reactive Oxygen Species Pathway
mTORC1 Signaling
Adipogenesis
Hypoxia
Myogenesis
DNA Repair
TNF-alpha Signaling via NF-kB
p53 Pathway
Glycolysis
Apoptosis
IL-2/STAT5 Signaling
Unfolded Protein Response
Epithelial Mesenchymal Transition
UV Response UP
Fatty Acid Metabolism
Cholesterol Homeostasis
Protein Secretion
Interferon Gamma Response
Androgen Response
Coagulation
Peroxisome
Allograft Rejection
Adj. P-value
0.03
0.02
0.01
0 500 750 1000 1750
Combined Score
B
Transcription Factors/Consensus Motif
Conserved RegenCM Markers
YY1
XBP1
USF2
THAP11
TEAD2
SREBF1
REST
NRF1
NR4A1
NFYa
NFE2L1
MYC
HIF1a
FLI1
ETS2
E2F6
CREB3
C
Gene Expression Z-scores in hiPSC-CM
Gene:
CREB3
E2F6
ETS2
FLI1
HIF1a
MYC
NFE2L1
NFYa
NR4A1
NRF1
REST
SREBF1
THAP11
USF2
XBP1
YAP1
YY1
Z-Score
5 4 3 2 1 0 -1 -2
CREB3 E2F6 ETS2 FLI1 HIF1a MYC NFE2L1 NFYa NR4A1 NRF1 REST SREBF1 THAP11 USF2 XBP1 YAP YY1
Adenovirus OE
D
PCA of TF OE in hiPCS-CM
PC2
10 5 0 -5 -10
-20 -10 0 10
PC1
CREB3
E2F6
ETS2
FLI1
HIF1a
LACZ
MYC
NFE2L1
NFYa
NR4A1
NRF1
REST
SREBF1
THAP11
USF2
XBP1
YAP1
YY1
E
Hallmark Pathways of UP DEGs in hiPSC-CM
E2F Targets
G2M Checkpoint
Estrogen Response Late
UV Response Up
TNFa Signaling Via NFkb
P53 Pathway
DNA Repair
PI3K AKT MTOR Signaling
TGFbeta Signaling
Apoptosis
Unfolded Protein Response
Hypoxia
Myogenesis
Androgen Response
MYC Targets V1
Protein Secretion
Oxidative Phosphorylation
Fatty Acid Metabolism
MTORC1 Signaling
MYC Targets V2
Glycolysis
Adipogenesis
ROS Pathway
Cholesterol Homeostasis
Mitotic Spindle
Estrogen Response Early
FLI1 ETS2 XBP1 NR4A1 CREB3 E2F6 HIF1a MYC NFE2L1 NFYa REST NRF1 SREBF1 THAP11 YAP USF2 YY1
Adj. P-value
0.01
0.02
0.03
0.04
GeneRatio
0.1
0.2
0.3
0.4
Hallmark Pathways of DOWN DEGs in hiPSC-CM
Oxidative Phosphorylation
Myogenesis
MYC Targets V1
Adipogenesis
DNA Repair
Hypoxia
Fatty Acid Metabolism
Angiogenesis
Epi-Mesench Transition
UV Response Up
Apoptosis
Apical Junction
UV Reponse Dn
Notch Signaling
P53 Pathway
WNT βcatenin Signaling
Protein Secretion
MTORC1 Signaling
FLI1 ETS2 XBP1 NR4A1 CREB3 E2F6 HIF1a MYC NFE2L1 NFYa REST NRF1 SREBF1 THAP11 YAP USF2 YY1
Adj. P-value
0.01
0.02
0.03
0.04
GeneRatio
0.05
0.10
0.15
0.20
F
Gene Expression Z-scores in hiPSC-CM with Adenovirus Combinations
Gene:
CREB3
HIF1a
MYC
NFE2L1
Z-Score
2 1 0 -1
CREB3 HIF1A M+H+C M+H+N MYC NFE2L1
Adenovirus OE
G
PCA of TF Combination OE in hiPCS-CM
PC2
20 10 0 -10
-20 -10 0 10 20
PC1
CREB3
HIF1a
LACZ
M+H+C
M+H+N
MYC
NFE2L1
H
Enrichment Score
NFE2L1 OE
0.05
0.00
0 2000 4000
p_adj: 0.5E-3 log2err: 0.2
ES: 0.05 NES: 2.51 size: 898
CREB3 OE
0.05
0.00
-0.05
0 2000 4000
CM4 ← enrichment → CM1
p_adj: 7.7E-6 log2err: 0.59
ES: 0.08 NES: 3.84 size: 768
HIF1A OE
0.0
-0.1
-0.2
0 2000 4000
p_adj: 0.14 log2err: 0.04
ES: -0.2 NES: -1.26 size: 167
I
Gene Expression Z-scores in hiPSC-CM with TF Combinations
Gene:
CCNT1
CREB3
MYC
Z-Score
2 1 0 -1
CREB3 LACZ M+H+C M+H+N MYC
Adenovirus OE
J
Wildtype
AAV^OE
P3
Collect
P7
K
qPCR
Log2FC from Neg Ctrl
20 15 10 5 0
CREB3 OE
HIF1a OE
MYC OE
NFE2L1 OE

**Fig. S5. Reprogramming CMs towards a RegenCM fate improves heart repair. (A)** Gene Set Enrichment analysis (mSIGDB Hallmark 2020) terms from conserved RegenCM markers. **(B)** Chosen TFs and corresponding motif (left) and their predicted downstream RegenCM marker targets (right) based on identified peaks surrounding conserved RegenCM genes. **(C)** Expression Z-scores from overexpression of each TF in hiPSC-CM for the respective TF gene (3 reps per TF). **(D)** Principal Component Analysis plot for overexpression of each TF and controls in hiPSC-CM (3 reps per TF). **(E)** Gene Set Enrichment analysis (mSIGDB Hallmark 2020) terms from DEGs up (left) or down (right) in hiPSC-CM with overexpression of each TF. **(F)** Expression Z-scores from overexpression of each TF combo in hiPSC-CM for the respective TF genes with single TF controls (3 reps per TF). **(G)** Principal Component Analysis plot for overexpression of each TF combo and single TF controls in hiPSC-CM (3 reps per TF). **(H)** Enrichment Plots for RegenCM (CM4) markers using significant markers of single TF controls in hiPSC-CM. **(I)** Expression Z-scores from overexpression of each TF combo in hiPSC-CM for *CCTN1*, *CREB3*, and *MYC* (3 reps per TF). **(J)** Schema for validation of AAV-mediated overexpression in wildtype mice. **(K)** qPCR of AAV-mediated overexpression in whole ventricular tissue using schema from (J) (n: Neg-3, *CREB3*-3, *HIF1a*-3, *MYC*-3, *NFE2L1*-3). **Statistics**: Statistics used were Fisher exact test with Benjamini-Hochberg correction (A, E) and weighted Kolmogorov-Smirnov multilevel split Monte Carlo algorithm adjusted with Benjamini-Hochberg method (H). **Abbreviations**: AAV-Adeno-associated Virus, DEGs-Differentially Expressed Genes, Epi-Epithelial, hiPSC-CMs-Human Induced Pluripotent Stem Cell-Derived Cardiomyocytes, OE-Overexpression, P-Postnatal Day, PCA-Principal Component Analysis, RegenCM-Regeneration-Competent Cardiomyocyte, ROS-Reactive Oxygen Species, TF-Transcription Factor.
