## Supplemental Tables for "An Evolutionarily Conserved Cardiomyocyte State Enables Heart Regeneration"

| NAME | SEQUENCE |
| --- | --- |
| CFL1_qpcr_R | 5' - ACC TCC TCG TAG CAG TTT G -3' |
| CFL1_qpcr_F | 5' - GAG CAA GAA GGA GGA TCT GG -3' |
| Cre_qPCR_F | 5' - GTC TCC AAC CTG CTG ACT GTG -3' |
| Cre_qPCR_R | 5' - GGA GCA TCT TCC AGG TGT GTT C -3' |
| cTNNT-qPCR-F | 5′ - TCGGGATAAAAGCAGTCTGG -3’ |
| cTNNT_qPCR_R | 5′ - CCCAAGCTATTGTGTGGCCT -3′ |
| CREB3_qPCR_F | 5' - AAA GTG GAG ATT TGG GGA CGG -3' |
| CREB3_qPCR_R | 5' - TCA GCA GGG AGC ACA GCA AA -3' |
| E2F6_qPCR_F | 5' - AAA CTG GGA GTC CGA AAG CG -3' |
| E2F6_qPCR_R | 5' - TGG GGA ACT GCT CCA AAA TTG C -3' |
| ETS2_qPCR_F | 5' - AAG AAT ATG GAC CAG GTA GCC CC -3' |
| ETS2_qPCR_R | 5' - ACT TCT TGC AGT GTT TGC TCT TC -3' |
| FLI_qPCR_R | 5' - TAG TTC ATG GGG TTG GAC TCG C -3' |
| FLI_qPCR_F | 5' - CAA TCA GCC AGT GAG GGT CAA C -3' |
| GAPDH_qPCR_R | 5' - TGT AGA CCA TGT AGT TGA GGT CA -3' |
| GAPDH_qPCR_F | 5' - AGG TCG GTG TGA ACG GAT TTG -3' |
| GSTA4_qPCR_F | 5' - GGC CCA AGC TCC ACT ATC CC -3' |
| GSTA4_qPCR_R | 5' - CCT GCA ACT TGT ACA ACT GTT CT -3' |
| HIF1A_qPCR_R | 5' - GTG GAA GTG GCA ACT GAT GAG C -3' |
| HIF1A_qPCR_F | 5' - CGG CGC GAA CGA CAA GAA AAA -3' |
| MYC_qPCR_F | 5' - CGG ATT CTC TGC TCT CCT CGA C -3' |
| MYC_qPCR_R | 5' - GAG CCT GCC TCT TTT CCA CAG A -3' |
| NFE2L1_qPCR_R | 5' - CCG GTC AGA AGA GGA GAC AAG -3' |
| NFE2L1_qPCR_F | 5' - CCT TTG GGG AGA ATG CTG AGT -3' |
| NFYA_qPCR_F | 5′- GGTGGACAAGGCCAAACCATC- 3′ |
| NFYA_qPCR_R | 5′- TCTGCTGGGTTTGACCCTGC- 3′ |
| NR4A1_qPCR_R | 5' - CCT CTT GTC CAC AGG GCA GT -3' |
| NR4A1_qPCR_F | 5' - GCA TTA TGG TGT CCG CAC ATG T -3' |
| NRF1_qPCR_R | 5' - CCG TTT CTT TCC TGT TGC CAC A -3' |
| NRF1_qPCR_F | 5' - CCC GAG GAC ACC TCT TAC GAT G -3' |
| PDHA1_qpcr_R | 5' - ACA TGT GCA TCG ATC CTC CT -3' |
| PDHA1_qpcr_F | 5' - GCA TCA ACC CCA CAG ACG AT -3' |
| REST_qPCR_F | 5' - AGG AGG GCT GTT TAC CAG CAG -3' |
| REST_qPCR_R | 5' - GTT AAG GCC ACA TTT GCC AGC A -3' |
| SREBF1_qPCR_F | 5' - ACG CCA TTG AGA AGC GCT ACC -3' |
| SREBF1_qPCR_R | 5' - ATG TAG TCG ATG GCC TTG CG -3' |
| TCAP_qpcr_R | 5' - GGA TGC CCA TCC GCA TCA T -3' |
| TCAP_qpcr_F | 5' - TGA CAC TGT CCA CAC GGC -3' |
| THAP11_qPCR_F | 5' - CAG GCT GCT ACA ACA ACT CGC -3' |
| THAP11_qPCR_R | 5' - AGG TGG AGA AGC ACC CAC TGA -3' |
| USF2_qPCR_R | 5' - CTG TGT TCC TGT CTG AAG CAC A -3' |

| | |
| --- | --- |
| USF2_qPCR_F | 5' - CCT ATT TCC CAG CGT CCA GTG -3' |
| XBP1_qPCR_R | 5' - AGC GCT GTC TTA ACT CCT GGT T -3' |
| XBP1_qPCR_F | 5' - GGC TCG AAT GAG TGA GCT GGA -3' |
| YAP_qPCR_F | 5' - AAG CTG CCC GAC TCC TTC TTC-3' |
| YAP_qPCR_R | 5' - GCT GGA GAG GAA TGA GCT CGA-3' |
| YY1_qPCR_R | 5' - CAG GAG GTG AGT TCT CTC CAA TG -3' |
| YY1_qPCR_F | 5' - AAG AAG TGG GAG CAG AAG CAG G -3' |

**Table S1.** qPCR Primer Sequences.

| Name | Company | Ref | RRID | Concentration |
| --- | --- | --- | --- | --- |
| Rabbit anti-CFL1 | ABClonal | A1704 | AB_2763756 | 1:1000 |
| Rabbit anti-PDHA1 | ABClonal | A13687 | AB_2861694 | 1:1000 |
| Rabbit anti-TCAP | ABClonal | A22731 | AB_3755598 | 1:5000 |
| Rabbit anti-PCM1 | Atlas Antibodies | HPA023374 | AB_1855073 | 1:250 |
| Goat anti-TdTomato | MyBioSource | MBS448092 | AB_2827808 | 1:500 |
| Rabbit anti-cTNNI | Abcam | AB47003 | AB_869982 | 1:250 |
| Rabbit anti-Tubulin | ABClonal | A6830 | AB_2863541 | 1:3000 |
| Goat anti-GFP | Rockland | 600-101-215 | AB_218182 | 1:500 |
| Rat anti-PH3 (S28) | Abcam | AB10543 | AB_2295065 | 1:200 |
| Mouse anti-cTNNT | Invitrogen | MA5-12960 | AB_11000742 | 1:250 |
| Donkey anti-Goat 555 | Invitrogen | A21432 | AB_2535853 | 1:500 |
| Donkey anti-Rabbit 647 | Invitrogen | A31573 | AB_2536183 | 1:500 |
| Goat anti-Rabbit 488 | Invitrogen | A11008 | AB_143165 | 1:500 |
| Donkey anti-Rat 647 | Invitrogen | A78947 | AB_2910635 | 1:500 |
| Goat anti-Rat 555 | Biotium | 20233 | AB_10854235 | 1:500 |
| Goat anti-Mouse 488 | Invitrogen | A21121 | AB_2535764 | 1:500 |
| Goat anti-Rabbit HRP | ABClonal | AB6721 | AB_955447 | 1:2000 |
| Donkey anti-Goat HRP | Cytek Biosciences | 72-8080-M001 | | 1:2000 |
| Rabbit anti-GAPDH HRP | Cell Signaling | 3683 | AB_1642205 | 1:5000 |
| Wheat Germ Agglutinin, Alexa Fluor 555 Conjugate | Invitrogen | W32464 | | 1:100 |
| Wheat Germ Agglutinin, Fluorescein Conjugate | Vector Labs | FL-1021 | AB_2336866 | 1:100 |
| Hoechst 33342 | BD Pharmingen | 561908 | AB_2869394 | 1:2000 |

**Table S2.** Antibodies.

| Target Gene | Guide Name | Sequence | Strand |
| --- | --- | --- | --- |

| | | | |
| --- | --- | --- | --- |
| CFL1 | Guide_2 | CCGGAAACATGGTGAGCATTAGG | + |
| CFL1 | Guide_6 | CCTTTCGTTTCCGGAAACATGGT | - |
| CFL1 | Guide_7 | GTATTTTTGATTTGTCCCTCAGG | + |
| CFL1 | Guide_24 | TGTCCCTCAGGCCTCTGGTGTGG | + |
| PDHA1 | Guide_2 | CCGGTGAGGTCGCCTGATCCCGG | - |
| PDHA1 | Guide_5 | CCGAGTGCTGGTTGCTTCCCGTA | - |
| PDHA1 | Guide_10 | GATGCAGACTGTGCGCCGGATGG | + |
| PDHA1 | Guide_19 | CCGCGTGAGTCTGCTGCGCTCCA | - |
| TCAP | Guide_4 | TGTCTACCCGGCCGGAAGAGGGG | + |
| TCAP | Guide_6 | GCATGAGACCTACCACCGGCAGG | + |
| TCAP | Guide_11 | CGGTGGTACAGCGCTCACCATGG | + |
| TCAP | Guide_18 | CCGGCCGGAAGAGGGGTGAGTGT | - |

**Table S3.** gRNA sequences against RegenCM genes used for CASAAV.
